# Co-expression network and functional analyses link wheat NIN-LIKE PROTEIN 5 to the sulfur deficiency response in roots

**DOI:** 10.64898/2026.11.30.770371

**Authors:** Anita Arenas-M, Silvia Velosa-Sarmiento, Ignacio Miño, Angelo-Paolo R. Saez, Antonia Salvo, Sadiye Hayta, Mark A. Smedley, Cristóbal Uauy, Elena A. Vidal, Javier Canales

**Affiliations:** Instituto de Bioquímica y Microbiología, Facultad de Ciencias, Universidad Austral de Chile, Valdivia, Chile; Instituto Milenio de Biología Integrativa (iBio), Santiago, Chile; Department of Crop Genetics, John Innes Centre, Norwich Research Park, Norwich, UK; Centro de Genómica y Bioinformática, Facultad de Ciencias, Ingeniería y Tecnología, Universidad Mayor, Santiago, Chile; Núcleo Milenio en Ciencia de Datos y Resiliencia Vegetal (PhytoLearning), Santiago, Chile

**Keywords:** Co-expression network, DAP-seq, NIN-LIKE PROTEIN, sulfate deficiency, sulfur, *TaNLP5*, transcription factor, transcriptome, *Triticum aestivum*, wheat

## Abstract

Sulfur (S) deficiency limits wheat (*Triticum aestivum*) growth and grain quality, but the transcription factors (TFs) that respond to S availability in its vegetative tissues have not been identified. We performed RNA-seq on leaves and roots of plants grown with or without sulfate, from tillering to late stem elongation. The response was almost absent at tillering and involved 540–1229 genes per tissue and stage during stem elongation. Co-expression analysis identified an S-deficiency module in each tissue, and both modules contained homeologs of *TaSLIM1*, a homolog of the Arabidopsis S-deficiency regulator SULFUR LIMITATION1. The root module also contained *TaNLP5*, a gene of the NIN-LIKE PROTEIN (*NLP*) family that mediates nitrate signaling, and *TaNLP5* was its most connected TF. *TaNLP5* was the only *NLP* gene induced by sulfate deficiency, mainly in roots. *TaNLP5* overexpression did not induce the root S-deficiency module, but lowered its expression under sufficient sulfate. In two independent *TaNLP5*-overexpressing lines, leaf sulfate content was higher than in the wild type under sufficient sulfate and lower under deficiency. *In vitro*, TaNLP5 bound few module genes. These results identify *TaNLP5* as an S deficiency-induced *NLP* of wheat roots that restrains the root S-deficiency module under sufficient sulfate.

**Highlight:** Sulfate deficiency induces the NIN-LIKE PROTEIN gene *TaNLP5* in wheat roots. Overexpression lowers root sulfur-deficiency module expression under sufficient sulfate, mostly without direct binding, and alters leaf sulfate content.

## Introduction

Sulfur (S) is an essential macronutrient that plants take up as sulfate and reduce to cysteine, the precursor of methionine, glutathione and other S-containing metabolites (Leustek *et al*., 2000; Takahashi *et al*., 2011). S deficiency in cereals became more frequent in Western Europe as atmospheric S inputs declined (Zhao *et al*., 1999), and S deposition to agricultural soils of the Northern Hemisphere is projected to decrease by a further 70–90% by the end of this century (Feinberg *et al*., 2021). In wheat (*Triticum aestivum*), which provides about one fifth of the calories and protein consumed worldwide (Shiferaw *et al*., 2013), S limitation changes the composition of the grain storage proteins (Wrigley *et al*., 1980; Godfrey *et al*., 2010), makes dough less extensible (Moss *et al*., 1981) and can increase free asparagine, the precursor of acrylamide, up to 30-fold (Muttucumaru *et al*., 2006).

Plants respond to S deficiency by increasing sulfate uptake and assimilation, and the transcriptional regulation of this response has been studied mainly in Arabidopsis (Fernández *et al*., 2024). The transcription factor (TF) SULFUR LIMITATION1 (SLIM1), also named ETHYLENE-INSENSITIVE3-LIKE3 (EIL3), is required to induce sulfate uptake genes (Maruyama-Nakashita *et al*., 2006). Together with EIL1, it controls most of the root response, whereas more than half of the leaf response depends on neither factor (Dietzen *et al*., 2020). S starvation also raises *O*-acetylserine (OAS) levels (Hirai *et al*., 2003), and a cluster of genes follows OAS levels independently of S status (Hubberten *et al*., 2012). This cluster includes *APR3* (encoding an adenosine 5′-phosphosulfate reductase, APR), *SDI1* and *SDI2* (Aarabi *et al*., 2016), *LSU1* (Piotrowska *et al*., 2024) and *GGCT2;1* (Joshi *et al*., 2019). In rice, EIL4 activates low-S-inducible genes in roots (Maruyama *et al*., 2026), but rice and *Setaria viridis* share only 58 S deficiency-responsive genes (Zenzen *et al*., 2024), so the response is not necessarily conserved among grasses.

In wheat, the response to S deficiency has been described at the physiological level and for a few genes. The sulfate influx capacity of wheat and barley roots increased more than tenfold 3–5 d after sulfate was removed from the nutrient solution (Clarkson and Saker, 1989). Sulfate transporter genes, the gene *sdi1* and *TaLSU1* are induced by S deficiency (Howarth *et al*., 2009; Buchner *et al*., 2010; Shinmachi *et al*., 2010; Uribe *et al*., 2022), and the wheat genome contains *SLIM1* homologs that have not been characterized. Genome-wide expression studies of S supply have focused on the developing grain (Dai *et al*., 2015; Yu *et al*., 2018; Curtis *et al*., 2019). For vegetative tissues, the available transcriptome data are microarrays of field-grown leaves and roots (Howarth *et al*., 2008; Gupta *et al*., 2017) and of durum wheat roots (Zamboni *et al*., 2017), all generated before the annotated reference genome (IWGSC, 2018). No transcriptome data exist for tillering and stem elongation, the stages at which the tissue tests proposed for diagnosing S deficiency are applied (Zhao *et al*., 1996; Blake-Kalff *et al*., 2000), and the TFs that respond to S deficiency in wheat roots and leaves have not been identified.

Regulators of nitrogen (N) nutrition are candidates for such TFs, because the assimilation of S is coordinated with that of N (Kopriva and Rennenberg, 2004; Haque *et al*., 2026). Cysteine is the first committed metabolite that contains both elements, and nitrate and sulfate act as signals that modify its synthesis (Hesse *et al*., 2004). In Arabidopsis, N starvation lowered APR activity and transcript levels (Koprivova *et al*., 2000). Conversely, S deprivation halved nitrate uptake in spinach (Prosser *et al*., 2001) and lowered nitrate reductase activity and transcript levels in tobacco leaves (Migge *et al*., 2000). In field-grown wheat, S fertilization increased N recovery efficiency from 42% to 70% (Salvagiotti *et al*., 2009). In Arabidopsis, nitrate supply induces sulfate uptake and assimilation, and the nitrate-responsive TFs TGA1 and TGA4 subsequently repress the sulfate transporter gene *SULTR1;2* (Basu *et al*., 2026). The other regulators that coordinate the two pathways are largely unknown.

The primary response to nitrate depends on NIN-LIKE PROTEIN (NLP) TFs, which bind nitrate-responsive *cis*-elements and activate nitrate-inducible genes (Konishi and Yanagisawa, 2013). Nitrate regulates NLP activity at the protein level, as NLP7 binds nitrate (Liu *et al*., 2022) and is retained in the nucleus when nitrate is available (Marchive *et al*., 2013). *NLP* transcript levels also change with N status. In rice, *OsNLP1*, *OsNLP3* and *OsNLP6* are induced by N starvation or low N supply (Alfatih *et al*., 2020; Z.S. Zhang *et al*., 2022; Xin *et al*., 2025). In wheat, the NLP family has been annotated (Kumar *et al*., 2018), and TaNLP7, named TaNLP3 by Xu *et al*. (2025), activates primary nitrate response genes (Xu *et al*., 2025; Yang *et al*., 2025).

NLPs also coordinate nitrate signaling with the responses to other nutrients. In Arabidopsis, they activate the *NIGT1/HHO* repressor genes, which are also induced by the phosphate starvation regulator PHR1 and repress nitrate transporter and *SPX* genes (Maeda *et al*., 2018; Ueda *et al*., 2020). In rice, OsNLP4 coordinates the expression of N and iron metabolism genes (Song *et al*., 2023), and OsNLP3 regulates nitrate transporter genes together with the phosphate starvation regulator OsPHR2 (Wang *et al*., 2025). NLPs are therefore candidates for a similar function in the coordination of N and S, but the evidence is indirect. Two observations link NLPs to S. NLP7 forms the first layer of the transcriptional cascade of the nitrate response, which includes TGA1 and TGA4 (Alvarez *et al*., 2020; Lamig *et al*., 2022). In addition, the transcripts of several *NLP* genes decreased in Arabidopsis leaves under chronic sulfate limitation (Luo *et al*., 2020). However, the induction of sulfate uptake by nitrate was not altered in *nlp6* or *nlp7* single mutants (Basu *et al*., 2026). The response of *NLP* genes to S availability has not been examined in wheat. Here, we used RNA-seq to analyze leaves and roots of wheat grown with sufficient or deficient sulfate supply, at tillering and at two stages of stem elongation, to identify the TFs that respond to S availability and to determine whether *NLP* genes are among them. *TaNLP5* was the only *NLP* gene induced by sulfate deficiency and the most connected TF in the root S-deficiency coexpression module. We therefore overexpressed it in wheat and mapped its binding sites *in vitro* to test whether it acts on S-responsive genes.

## Materials and methods

### Plant material and glasshouse growth conditions

The spring bread wheat (*Triticum aestivum* L.) cultivar Pantera-INIA CL (hereafter Pantera; Instituto de Investigaciones Agropecuarias, INIA, Chile) was grown in a glasshouse at the Estación Experimental Agropecuaria Austral of the Universidad Austral de Chile (Valdivia, Chile, 39°47′ S, 73°14′ W), in the facility described by Arenas-M *et al*. (2022). Plants were grown under natural light in 1-L polyethylene terephthalate pots (11 cm in diameter and 13 cm deep), filled with a 2:1 (v/v) mixture of perlite and sand, a low-nutrient substrate that allowed the sulfur supply to be controlled from germination. Pots were covered with black polyethylene bags to exclude light from the root zone. Seeds were sown directly in the pots and seedlings were thinned to three plants per pot after emergence. Pots were arranged in a completely randomized design and their positions were rotated at least once a week. Air temperature and global solar radiation were recorded hourly by the Austral station of the agrometeorological network of INIA (AGROMET), and day length was calculated for the latitude of the glasshouse. Between the first and the last sampling, the daily mean air temperature ranged from 9.1 to 14.5 °C (minimum 1.9 °C, maximum 22.2 °C), the daily maximum of solar radiation from 743 to 1025 W m^−2^ and day length from 13.1 to 14.0 h (Supplementary Table S1).

Sulfate treatments were applied from sowing. Pots were irrigated with 200 ml of a modified Hoagland nutrient solution based on that of Dai *et al*. (2015), and each application was alternated with 200 ml of demineralized water to prevent salt accumulation in the substrate. The sulfate-sufficient solution (+S) supplied 2 mM sulfate as K_2_SO_4_, which was replaced by 4 mM KCl in the sulfate-deficient solution (–S), so that both solutions had the same potassium concentration.

Developmental stages were scored on the main shoot of the +S plants on the decimal scale of Zadoks *et al*. (1974), and the –S plants were sampled on the same days. The youngest leaf and the roots were harvested separately at Z2.1 (main shoot and one tiller), Z3.1 (first node detectable) and Z3.9 (flag leaf ligule just visible), between 10.30 h and 11.30 h, frozen immediately in liquid nitrogen and stored at –80 °C. Three biological replicates were collected per tissue, stage and treatment. Each biological replicate consisted of three pots with three plants each, and the tissue of the nine plants was pooled before freezing. Eighteen pots (nine per treatment) were harvested at each developmental stage. Dry weight was determined after drying at 65 °C for 48 h. Sulfate was extracted from frozen tissue in ultrapure water, quantified with the Sulfate Assay Kit (MAK132, Sigma-Aldrich) and expressed per unit of fresh weight.

### Generation of *TaNLP5*-overexpressing wheat lines

The coding sequence of *TaNLP5-6D* (*TraesCS6D02G091000* in IWGSC RefSeq v1.1; *TraesCS6D03G0195600* in v2.1) was synthesized with Golden Gate overhangs and cloned into a Level 1 acceptor vector, where it was placed between the rice *ubiquitin 3* promoter and the *NOS* terminator. This expression cassette was then assembled by Golden Gate (MoClo) cloning into the Level 2 binary vector pGoldenGreenGate (Smedley *et al*., 2021), which also carries an intron-containing hygromycin phosphotransferase (*hpt*) gene driven by the switchgrass *ubiquitin 2* promoter for selection in plants. The binary vector was introduced into *Agrobacterium tumefaciens* strain AGL1, and the integrity of the construct in the bacterial clones was verified before plant transformation.

The spring wheat cultivar Fielder was transformed at the John Innes Centre (Norwich, UK) by *Agrobacterium*-mediated transformation of immature embryos, following the protocol of Hayta *et al*. (2021). Immature embryos isolated from developing grains were pre-treated by centrifugation, inoculated with *A. tumefaciens* and co-cultivated for 3 d. Following co-cultivation, the embryos recovered on medium with Timentin and without hygromycin selection. Transformed calli were then selected in two successive rounds on hygromycin, regenerated and rooted under selection, and the resulting plantlets were acclimatized and transferred to soil. Transformation efficiency ranged from 18% to 30%, depending on the quality of the donor material. The transgene copy number of the primary (T0) transformants was estimated at the John Innes Centre by quantitative real-time PCR with TaqMan probes for *hpt* and for the endogenous *CONSTANS*-like gene *CO2* (Bartlett *et al*., 2008; Hayta *et al*., 2019, 2026). Twenty T0 lines were analyzed. The estimated transgene copy number ranged from 0 to 33 (median, 2). The transgene was detected in 18 of the 20 lines, and six lines carried a single copy.

Two independent single-copy T0 lines were selected and propagated to the T2 generation by speed breeding. In every generation, the presence of the transgene was confirmed by PCR amplification of a 335 bp fragment of *hpt* with the primers HygF and HygR (Hayta *et al*., 2021) from leaf genomic DNA extracted with the cetyltrimethylammonium bromide (CTAB) method (Yu *et al*., 2017). The resulting homozygous T2 lines, named TaNLP5-OE1 and TaNLP5-OE2, were used in the experiments described below.

### Hydroponic growth and phenotyping of *TaNLP5*-overexpressing lines

The TaNLP5-OE lines and the untransformed cultivar Fielder, their isogenic wild-type background, were grown in an aerated hydroponic system. Seeds of similar weight (50±2 mg) were germinated for 7 d on absorbent paper moistened with sterile water (16 h light/8 h dark). Seedlings were then transferred to opaque containers (31.5×21.5×13 cm) whose lids supported the plants; each seedling was held at the crown with hydrophobic cotton so that only the roots were in contact with the nutrient solution. Genotypes were distributed at random within each container, and each container held a single sulfate treatment. Plants were grown for 14 d in a growth chamber with a 14 h light/10 h dark photoperiod at 22 °C during the day and 18 °C at night. The nutrient solutions were those of the glasshouse experiment and were renewed 4, 8 and 12 d after transfer.

We carried out three independent experiments for the transcriptome and the phenotypic analyses, each with new seedlings grown in new containers. Within each experiment, plants of the same genotype and treatment were pooled to form a single biological replicate, so that the three biological replicates per genotype and treatment correspond to the three experiments. For RNA-seq, Fielder and line TaNLP5-OE1 were grown with five plants per genotype in each container; on day 14, the roots of the five plants were pooled, frozen in liquid nitrogen and stored at –80 °C. For phenotyping, Fielder, TaNLP5-OE1 and TaNLP5-OE2 were grown with +S or –S, and the leaves or the roots of five plants were pooled for each replicate. On day 14, the fresh weight of leaves and roots was recorded, and dry weight was determined after drying at 65 °C for 48 h. Chlorophyll was extracted from frozen leaf powder with 96% ethanol and quantified spectrophotometrically (Lichtenthaler and Wellburn, 1983). Sulfate was extracted from 20–30 mg of ground dry tissue in ultrapure water, quantified with the Sulfate Assay Kit (MAK132, Sigma-Aldrich) and expressed per unit of dry weight.

### RNA-seq and differential expression analysis

Total RNA was extracted from 100 mg of frozen ground tissue with the Plant Total RNA Mini Kit (Geneaid), including the on-column DNase treatment. mRNA libraries were sequenced as 150 bp paired-end reads. For the glasshouse experiment, Novogene sequenced poly(A)-selected, non-stranded libraries on an Illumina NovaSeq 6000 platform (median, 27 million read pairs). For the hydroponic experiment, TCL Group (Chile) sequenced strand-specific libraries on a DNBSEQ-G400 platform (MGI) (median, 17.5 million read pairs). Reads were trimmed with fastp v1.3.7 (Chen, 2023), and transcript abundance was estimated with kallisto v0.51.1 (Bray *et al*., 2016) against the IWGSC RefSeq v2.1 annotation (Zhu *et al*., 2021) and summed per gene. Genes with low expression were removed and counts were normalized by the trimmed mean of *M*-values method (Robinson and Oshlack, 2010). Differential expression was analyzed with the quasi-likelihood generalized linear models of edgeR (Robinson *et al*., 2010; Lun *et al*., 2016). In the glasshouse experiment, –S and +S plants were compared separately for each tissue and stage against a fold-change threshold of 1.5 (McCarthy and Smyth, 2009), and genes with a false discovery rate (FDR) <0.05 were considered differentially expressed. The stage × treatment interaction was tested for each tissue in a model that included the three stages. Principal component analysis used variance-stabilized counts (Love *et al*., 2014). In the hydroponic experiment, the 12 root libraries were analyzed with a single model, and genes with an FDR <0.05 and |log_2_ fold change| ≥1 were considered differentially expressed. The root S-deficiency module was tested as a gene set with the rotation test fry (Wu *et al*., 2010; Ritchie *et al*., 2015) and with a module score, the mean of the gene-wise *z*-scores of the module genes. Expression is reported as counts per million (CPM). Parameters are given in Supplementary Protocol S1.

### Co-expression network analysis

Weighted gene co-expression networks were constructed separately for leaves and roots with WGCNA v1.74 (Langfelder and Horvath, 2008). Each network used the genes that were differentially expressed at one or more stages (1462 in leaves, 788 in roots) and their expression in the 18 libraries of that tissue. Signed hybrid networks were built from biweight midcorrelations, with a minimum module size of 30 genes. The association of each module with the treatment was estimated within each stage as the Pearson correlation between the module eigengene and the treatment. Gene Ontology (GO) enrichment of the modules was tested with clusterProfiler (Wu *et al*., 2021). TFs were identified from the wheat integrative regulatory network wGRN (Chen *et al*., 2023) and ranked within each module by their intramodular connectivity (Supplementary Protocol S1).

### Phylogenetic analysis of the NLP family

Wheat *NLP* genes were named according to Kumar *et al*. (2018); in this nomenclature, the gene named *TaNLP3* by Xu *et al*. (2025) is *TaNLP7*. The NLP proteins of wheat, rice and Arabidopsis were aligned with MAFFT (Katoh and Standley, 2013), and the alignment was trimmed with trimAl (Capella-Gutiérrez *et al*., 2009). A maximum-likelihood tree was inferred with IQ-TREE (Minh *et al*., 2020) under the model selected with ModelFinder (Kalyaanamoorthy *et al*., 2017), with ultrafast bootstrap support (Hoang *et al*., 2018) (Supplementary Protocol S1).

### RT-qPCR

RT-qPCR was performed on the RNA samples of the glasshouse experiment with Brilliant II SYBR Green QPCR Master Mix (Agilent) on an AriaMx Real-Time PCR System (Agilent), with the touchdown program of Zhang *et al*. (2015). The specificity of the primers (Supplementary Table S2) was checked *in silico* with SeqKit (Shen *et al*., 2016). Quantification cycles and amplification efficiencies were estimated with Real-time PCR Miner (Zhao and Fernald, 2005), and expression was normalized to the ubiquitin-conjugating enzyme gene *TraesCS4A03G1022700*, one of the stably expressed wheat genes identified by Borrill *et al*. (2016). Root RNA of Fielder, TaNLP5-OE1 and TaNLP5-OE2 from the hydroponic experiment was analyzed in the same way, except that expression was normalized to the geometric mean of *TraesCS1A03G0716700* and *TraesCS5A03G0037100*, the two most stable of four candidate reference genes in these samples (Supplementary Protocol S1; Supplementary Table S2).

### DAP-seq

DNA affinity purification sequencing (DAP-seq; O’Malley *et al*., 2016; Bartlett *et al*., 2017) was performed by CD Genomics (Shirley, NY, USA) with genomic DNA from roots of cv. Fielder and a HaloTag–TaNLP5-6D fusion protein expressed *in vitro*. Two TaNLP5 replicates and a control without TaNLP5 protein (Halo control) were sequenced as 150 bp paired-end reads on a NovaSeq 6000 platform (Illumina), which yielded 133–136 million read pairs per library. Reads were trimmed with fastp (Chen, 2023), aligned to IWGSC RefSeq v1.0 (IWGSC, 2018) with BWA-MEM (Li, 2013, Preprint) and filtered with SAMtools (Danecek *et al*., 2021). Peaks were called on the pooled replicates against the Halo control with MACS3 (Zhang *et al*., 2008), and coverage tracks were generated with deepTools (Ramírez *et al*., 2016).

Each peak was positioned at its summit and compared with the same number of GC-matched random regions. Enrichment of transposable element (TE) superfamilies of the ClariTE annotation (IWGSC, 2018) was calculated as in Zhang *et al*. (2021), and peaks more than 10 kb from the nearest high-confidence gene were considered distal. Motifs were discovered *de novo* in the peaks outside TEs with MEME-ChIP (Machanick and Bailey, 2011), after extracting the sequences with BEDTools (Quinlan and Hall, 2010) and clustering them with CD-HIT (Fu *et al*., 2012). They were compared with JASPAR 2024 CORE plants (Rauluseviciute *et al*., 2024) using Tomtom (Gupta *et al*., 2007), and their occurrences were mapped with FIMO (Grant *et al*., 2011). A gene was considered a proximal target when it was the nearest gene to a peak within 10 kb (Zhang *et al*., 2021), and a high-confidence target when a peak lay within 2.5 kb of its transcription start site (TSS; Y. Zhang *et al*., 2022). Enrichment of target genes was tested with Fisher’s exact test in nine gene sets (Supplementary Table S3), which included the differentially expressed genes of S transport and metabolism (Takahashi *et al*., 2011) and two sets of nitrate response genes. The expression of the target genes was tested with fry and camera (Wu and Smyth, 2012) (Supplementary Table S4). TFs differentially expressed between TaNLP5-OE1 and Fielder were intersected with the target genes, and their predicted targets in wGRN were tested for enrichment in the root S-deficiency module (Supplementary Table S5). The protocol and the parameters are given in Supplementary Protocol S1.

### Statistical analysis

Unless stated otherwise, *n* refers to biological replicates, tests were two-sided, and *P*-values were adjusted by the Benjamini–Hochberg method (Benjamini and Hochberg, 1995). Dry weight, sulfate content and relative expression measured by RT-qPCR were compared between –S and +S plants within each tissue and stage with Student’s *t*-test (*n*=3), and the effects of the treatment and of the stage × treatment interaction on dry weight and sulfate content were tested by two-way ANOVA. The traits of Fielder, TaNLP5-OE1 and TaNLP5-OE2 were log_2_-transformed and analyzed by two-way ANOVA (genotype × treatment) with the experiment as a blocking factor, and each line was compared with Fielder within each treatment with Dunnett’s test (Dunnett, 1955). Relative expression in the roots of these three genotypes was compared between all pairs of genotype × treatment groups with two-sided *t*-tests on log_2_-transformed values, using the pooled variance of the six groups. Analyses were performed in R v4.5.3 and Python v3.12 (Supplementary Protocol S1).

## Results

### Sulfate deficiency changes the transcriptome of wheat leaves and roots during stem elongation

To identify TFs that respond to S availability in wheat, we grew plants in the glasshouse with the +S or the –S nutrient solution and sampled leaves and roots at tillering (Zadoks stage Z2.1) and at two stages of stem elongation (Z3.1 and Z3.9). At Z2.1, the –S plants resembled the +S plants, and neither dry weight nor sulfate content differed significantly between treatments (Fig. 1A–C). At Z3.1 and Z3.9, the –S plants were shorter and lighter green, their leaf dry weight was 35% and 22% lower than that of the +S plants, and their root dry weight was lower only at Z3.9 (Fig. 1A, B). Sulfate content was significantly lower in roots at Z3.1 and Z3.9 and in leaves at Z3.9 (Fig. 1C). The stage × treatment interaction was significant for dry weight, but not for sulfate content (Fig. 1B, C). The effect of the –S treatment on growth thus appeared during stem elongation.

**Fig. 1.**
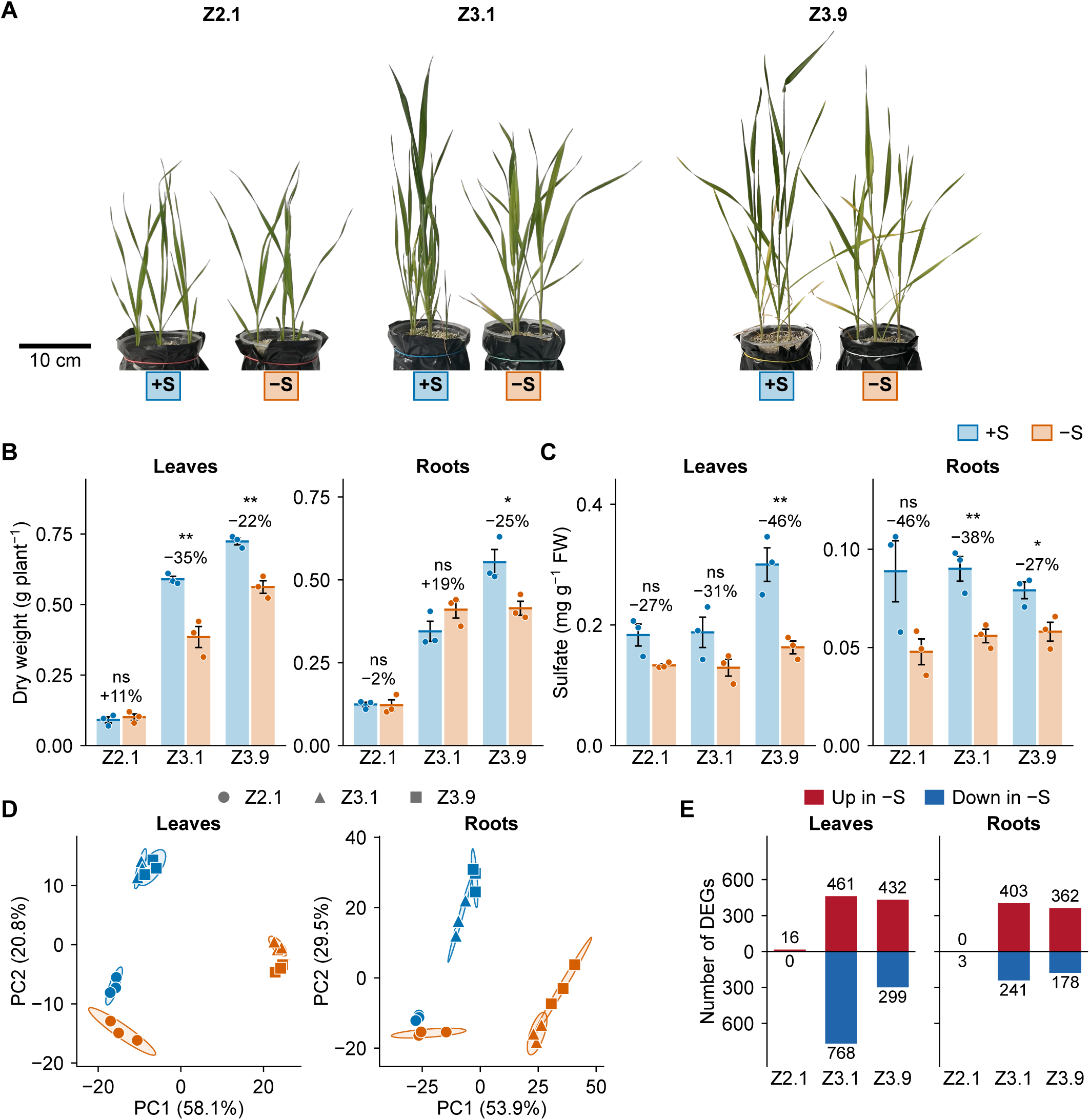
Growth, sulfate content and transcriptome of wheat plants under sulfate deficiency. Wheat (cv. Pantera) was grown in the glasshouse with a sulfate-sufficient (+S) or a sulfate-deficient (–S) nutrient solution. Leaves and roots were sampled at Zadoks stages Z2.1, Z3.1 and Z3.9. (A) Representative plants, shown at the same scale (scale bar, 10 cm). (B) Dry weight. (C) Sulfate content per unit of fresh weight (FW). In (B) and (C), bars are means ±SE of three biological replicates (dots). Percentages give the change in –S relative to +S. Asterisks indicate significant differences between treatments at each stage (two-sided Student’s *t*-test; \**P*<0.05, \*\**P*<0.01; ns, not significant). In the two-way ANOVA, the stage × treatment interaction was significant for dry weight (leaves, *P*<0.001; roots, *P*=0.005) and not for sulfate content (leaves, *P*=0.069; roots, *P*=0.46). (D) Principal component analysis of the leaf and root transcriptomes, calculated from the 1000 most variable genes of each tissue (*n*=3 biological replicates per treatment and stage). Ellipses are 95% data ellipses of each group. (E) Number of genes up-regulated (positive values) or down-regulated (negative values) by –S (edgeR; fold change >1.5, FDR<0.05). **Alt text:** Photographs of wheat plants and bar charts showing that plants grown without sulfate have a lower dry weight and sulfate content during stem elongation, with a principal component analysis and counts of differentially expressed genes in leaves and roots.

We then analyzed the transcriptome of the same samples by RNA-seq. The first principal component separated the –S samples of Z3.1 and Z3.9 from all others, whereas the two treatments lay close together at Z2.1 (Fig. 1D). Accordingly, only 16 genes in leaves and three in roots were differentially expressed at Z2.1, compared with 540 to 1229 genes per tissue at Z3.1 and Z3.9 (Fig. 1E). In a model that included the three stages, the response to –S differed significantly between stages for 3142 genes in leaves and 1285 in roots. They included 76% of the differentially expressed genes of leaves and 70% of those of roots. Between Z3.1 and Z3.9, the response differed for only 48 genes in leaves and none in roots. RT-qPCR of five genes of the S-deficiency response, among them two *TaSLIM1* genes, reproduced the timing and the magnitude of the response detected by RNA-seq (Pearson’s *r*=0.98; Supplementary Fig. S1; Supplementary Table S2). The transcriptome thus responded to –S from the first stage of stem elongation.

Most genes responded in one tissue only. Of the 1462 genes that responded in leaves and the 788 that responded in roots, 326 were common to both tissues (Supplementary Fig. S2). To describe this response, we grouped the differentially expressed genes of each tissue into co-expression modules, nine in leaves (L1–L9) and four in roots (R1–R4) (Supplementary Fig. S3). Only one module was correlated with the treatment at Z2.1, whereas 12 of the 13 modules were correlated at Z3.1 and at Z3.9 (Supplementary Fig. S4). The largest of the modules positively correlated with the –S treatment were L1 in leaves (324 genes) and R1 in roots (247 genes). Both were enriched in GO terms of the response to S starvation, and their eigengenes were higher in –S at Z3.1 and Z3.9 (Fig. 2A). We refer to them as the leaf and root S-deficiency modules.

**Fig. 2.**
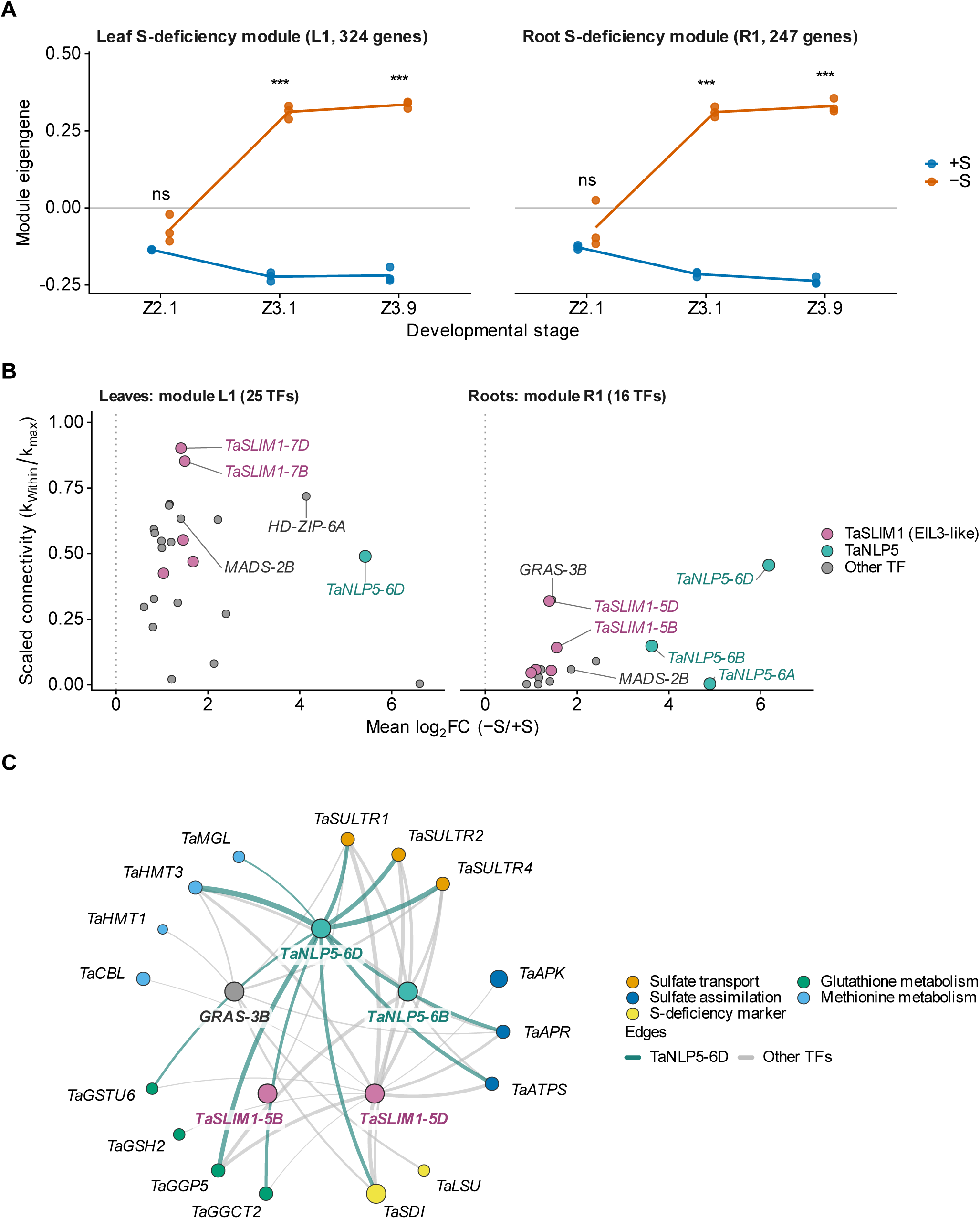
*TaNLP5-6D* is the most connected transcription factor of the root S-deficiency module. (A) Eigengenes of the co-expression modules induced by sulfate deficiency in leaves (L1, 324 genes) and in roots (R1, 247 genes). Dots are biological replicates (*n*=3 per stage and treatment); lines join the treatment means. Asterisks refer to the correlation between eigengene and treatment at each stage (Pearson correlation, *n*=6; two-sided test with Benjamini–Hochberg adjustment across modules and stages; ***FDR<0.001; ns, not significant). (B) Transcription factors (TFs) of modules L1 (25 TFs) and R1 (16 TFs). The *x*-axis shows the log_2_ fold change (– S/+S) averaged across stages. The *y*-axis shows the intramodular connectivity relative to the module maximum (kWithin/kmax). Homeologs of *TaSLIM1* and *TaNLP5* are colored; other labeled TFs are named by family and chromosome. (C) Co-expression of the five most connected TFs of module R1 (inner ring) with the genes of sulfur transport and metabolism of the same module (outer ring). Each outer node is a gene family in which homeologs and paralogs are merged (47 genes in 16 families); node size increases with the number of genes (one to six), and node color indicates the functional category. An edge joins a TF and a gene family when the topological overlap (TOM) between the TF and at least one gene of the family is ≥0.20, and edge width increases with the TOM (0.20–0.40). The edges of *TaNLP5-6D* are shown in teal. All modules are shown in Supplementary Figs S3 and S4. **Alt text:** Line plots of two module eigengenes that increase under sulfate deficiency, a scatter plot ranking transcription factors by connectivity in which *TaSLIM1* and *TaNLP5* homeologs stand out, and a network diagram in which *TaNLP5-6D* is connected to most families of sulfur transport and metabolism genes of the root module.

We next asked which processes responded in each tissue. S transport and metabolism responded in both. Of the S transport and metabolism genes (Supplementary Table S3), 54 were differentially expressed in leaves and 54 in roots, 50 of them with higher expression in –S in each tissue. They included sulfate transporter, ATP sulfurylase and APR genes, and genes of glutathione and methionine degradation. The other modules were enriched in different processes in each tissue (Supplementary Fig. S3). In leaves, a second module with higher expression in –S was enriched in cysteine biosynthesis genes, and modules with lower expression were enriched in light-harvesting and Calvin cycle genes. In roots, the two modules with lower expression were enriched in nicotianamine biosynthesis and nitrate assimilation genes. Accordingly, two nitrate reductase genes and four high-affinity nitrate transporter (*TaNRT2*) genes (Sigalas *et al*., 2024) were down-regulated in –S roots, and one *TaNRT2* gene was up-regulated (Supplementary Table S3). Sulfate deficiency induced genes of S transport and metabolism in both tissues and lowered the expression of nitrate assimilation genes in roots.

### Transcription factors that respond to sulfate deficiency in wheat include *TaSLIM1* and *TaNLP5*

To find the TFs associated with the response to sulfate deficiency, we searched the two S-deficiency modules. L1 contained 25 TFs and R1 contained 16, all of them with higher expression in –S than in +S (Fig. 2B). Both modules included the same five homeologs of the two *TaSLIM1* genes, on chromosome groups 5 and 7, and two of them, *TaSLIM1-7D* and *TaSLIM1-7B*, were the most connected TFs of L1. R1 also included the three homeologs of the *NLP* gene *TaNLP5*. *TaNLP5-6D* was the most connected TF of R1 and the one with the largest response to –S (Fig. 2B, C). L1 also contained *TaNLP5-6D*, which in leaves passed the expression filter only at Z3.1 and ranked 15th among the 25 TFs of the module.

### *TaNLP5* is the only wheat *NLP* gene induced by sulfate deficiency in roots

Because *TaNLP5-6D* was the most connected TF of the root S-deficiency module, we examined *TaNLP5* expression. The three homeologs were induced by –S in roots during stem elongation, from very low expression. At Z3.1 and Z3.9, *TaNLP5-6D* was at or below 0.5 CPM in every +S replicate and had means of 9.5 and 12.7 CPM in –S (Fig. 3A). At Z2.1, *TaNLP5-6B* did not respond and the other two homeologs did not pass the expression filter. In leaves, only *TaNLP5-6D* passed the expression filter, at Z3.1, where it was induced from 0.03 to 1.3 CPM.

**Fig. 3.**
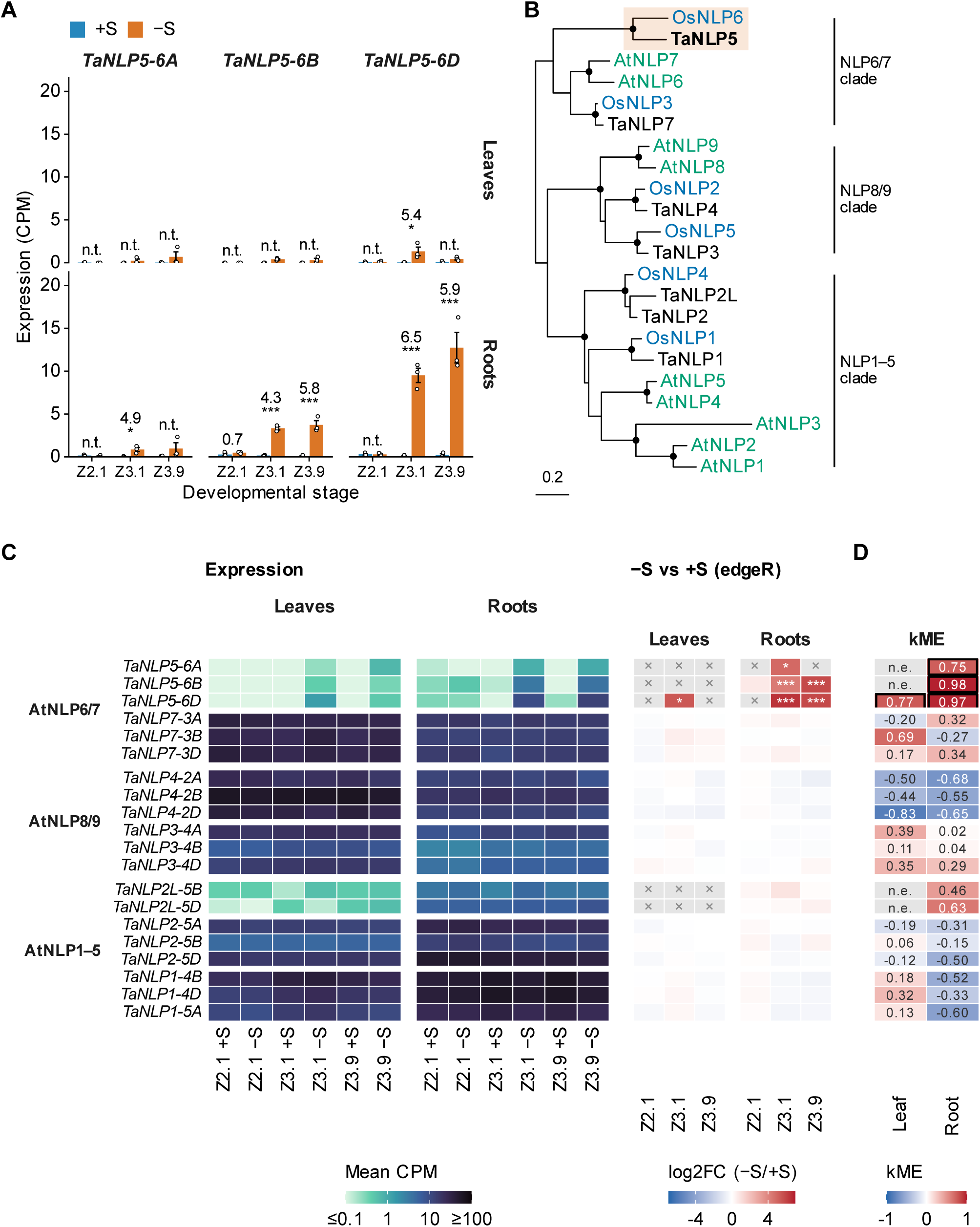
*TaNLP5* is the only wheat *NLP* gene induced by sulfate deficiency in roots. (A) Expression of the three *TaNLP5* homeologs in leaves and roots (glasshouse experiment). Bars are means ±SE of three biological replicates (dots), in counts per million (CPM). Values above the bars are log_2_ fold changes (–S/+S). Asterisks indicate differential expression (edgeR; *FDR<0.05, ***FDR<0.001); n.t., not tested because the gene did not pass the expression filter. (B) Maximum-likelihood tree of the NLP proteins of wheat (Ta), rice (Os) and Arabidopsis (At). The tree was rooted with NIT2 of *Chlamydomonas reinhardtii* (not shown), and one homeolog is shown per wheat gene. Dots mark nodes with Shimodaira–Hasegawa-like approximate likelihood ratio test (SH-aLRT) support ≥80% and ultrafast bootstrap support ≥95%. Scale bar, substitutions per site. *TaNLP2L* is a provisional name for an unnamed gene (*TraesCS5B03G1216700* and *TraesCS5D03G1097500*). (C) Expression of the 20 wheat *NLP* genes, ordered as in the tree and grouped by their closest Arabidopsis NLPs. Left, mean CPM; right, log_2_ fold change (– S/+S). Asterisks are as in (A); crosses mark genes that were not tested. (D) Correlation between the expression of each *NLP* gene and the eigengene of the S-deficiency module of leaves (L1) or roots (R1) (module membership, kME). Black outlines mark module genes; n.e., not expressed. The complete tree is shown in Supplementary Fig. S5. **Alt text:** Bar charts showing the induction of the three *TaNLP5* homeologs in roots under sulfate deficiency, a phylogenetic tree of *NLP* proteins, and heat maps of the expression of the 20 wheat NLP genes, of which only *TaNLP5* responds.

In a maximum-likelihood tree of the NLP proteins of wheat, rice and Arabidopsis, the TaNLP5 homeologs were sister to rice OsNLP6 and grouped with AtNLP6 and AtNLP7. TaNLP7, the other wheat NLP of this group, was sister to OsNLP3 (Fig. 3B; Supplementary Fig. S5).

We also asked whether other members of the family responded to sulfate deficiency. Of the 20 wheat *NLP* genes, only the *TaNLP5* homeologs were differentially expressed in roots, and they were the *NLP* genes whose expression was most closely correlated with the eigengene of the root S-deficiency module (Fig. 3C, D). In leaves, *TaNLP5-6D* was also the only *NLP* gene induced by –S, at a much lower level than in roots (Fig. 3A, C). *TaNLP5* was thus the only wheat *NLP* gene induced by sulfate deficiency, mainly in roots, and we selected it for functional analysis.

### *TaNLP5* overexpression lowers the expression of the root S-deficiency module under sufficient sulfate and alters leaf sulfate content

To test whether TaNLP5 acts on the root S-deficiency module, we overexpressed the coding sequence of *TaNLP5-6D* in cv. Fielder. Two independent lines, TaNLP5-OE1 and TaNLP5-OE2, were grown with Fielder for 14 d in hydroponic culture with +S or –S, in three independent experiments (Supplementary Fig. S6A, B). Because *TaNLP5* was induced by –S mainly in roots, we first compared the root transcriptomes of Fielder and of line TaNLP5-OE1 by RNA-seq. Transcripts assigned to *TaNLP5-6D*, which include those of the transgene, were 4.4-fold higher in TaNLP5-OE1 than in Fielder under +S and 5.6-fold higher under –S, and the endogenous gene was induced 2.6-fold by –S in Fielder (Fig. 4A; Supplementary Fig. S7A).

**Fig. 4.**
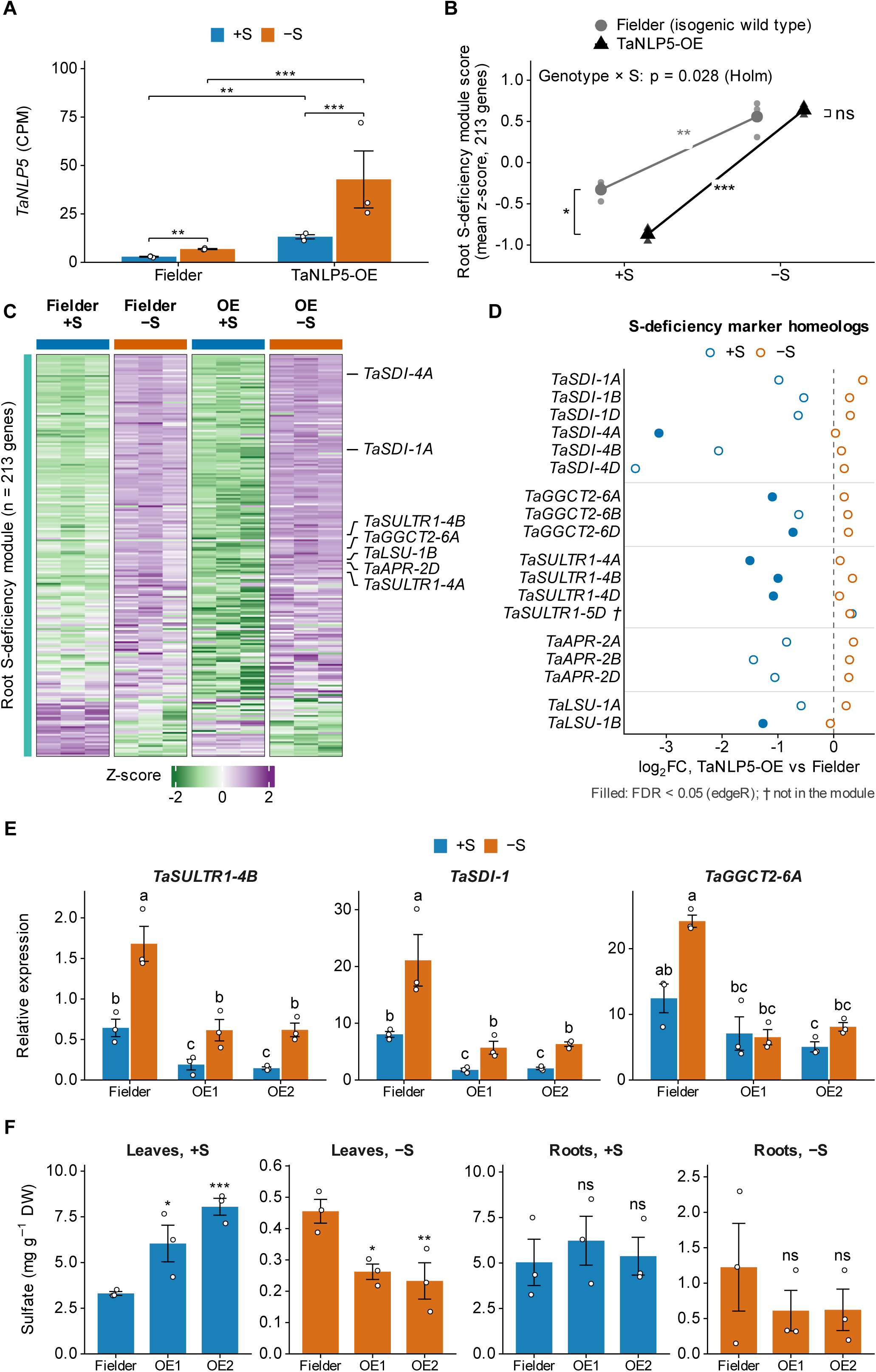
*TaNLP5* overexpression lowers the expression of the root S-deficiency module under sufficient sulfate and alters leaf sulfate content. Fielder (wild type) and *TaNLP5*-overexpressing lines were grown in hydroponic culture for 14 d with +S or –S. (A–D) RNA-seq of roots of Fielder and line TaNLP5-OE1 (labeled TaNLP5-OE, or OE in C; *n*=3 biological replicates). (A) Expression of *TaNLP5* (*TraesCS6D03G0195600*) in counts per million (CPM). Bars are means ±SE, and dots are replicates. Asterisks refer to quasi-likelihood F-tests (edgeR; **FDR<0.01, ***FDR<0.001). (B) Module score (mean *z*-score of the 213 module genes expressed in this experiment). Small symbols are replicates and large symbols are means. Asterisks refer to contrasts of a linear model fitted to the scores (two-sided *t*-tests with Holm adjustment; \**P*<0.05, \*\**P*<0.01, \*\*\**P*<0.001; ns, not significant). The *P*-value of the genotype × treatment interaction is also shown. (C) Heat map of the module genes (*z*-scores), ordered by their response to –S in Fielder, with selected marker genes labeled. (D) Log_2_ fold change between TaNLP5-OE1 and Fielder of 18 genes of five S-deficiency marker families, under +S and under –S. Filled symbols, FDR<0.05 (edgeR, as in A). The dagger marks a gene that does not belong to the module. (E) Relative expression of *TaSULTR1-4B*, *TaSDI-1* and *TaGGCT2-6A* in roots of Fielder and of two independent overexpressing lines (OE1, TaNLP5-OE1; OE2, TaNLP5-OE2), measured by RT-qPCR and normalized to the geometric mean of *TraesCS1A03G0716700* and *TraesCS5A03G0037100*. Bars are means ±SE of three biological replicates (dots). Within each gene, different letters indicate significant differences (two-sided *t*-tests on log_2_-transformed values with Benjamini–Hochberg adjustment; *P*<0.05). (F) Leaf and root sulfate content (means ±SE of three independent experiments, dots). Asterisks indicate differences from Fielder within each treatment (two-way ANOVA of log_2_-transformed values with the experiment as a blocking factor, followed by two-sided Dunnett’s tests; symbols as in B). DW, dry weight. Further data from this experiment are shown in Supplementary Figs S6 and S7. **Alt text:** Charts and a heat map of root RNA-seq data showing that genes of the root S-deficiency module are expressed at lower levels in a *TaNLP5*-overexpressing line than in Fielder under sufficient sulfate but not under deficiency. Bar charts of RT-qPCR data show that two of three marker genes are expressed at lower levels in roots of two overexpressing lines under sufficient sulfate. Further bar charts show that leaves of the two lines contain about twice as much sulfate as Fielder leaves under sufficient sulfate and about half as much under deficiency.

We then used the root S-deficiency module to test whether *TaNLP5* overexpression affected the response to sulfate deficiency. The module score, the mean *z*-score of its 213 expressed genes, was higher under –S than under +S in both genotypes. Under +S, the score was significantly lower in TaNLP5-OE1 than in Fielder, whereas under –S the genotypes did not differ significantly (Fig. 4B; Supplementary Fig. S7B). The difference under +S was not limited to a few genes, as the mean *z*-score was lower in TaNLP5-OE1 than in Fielder for 171 of the 213 module genes (Fig. 4C). Of 18 genes of five S-deficiency marker families (*SDI*, *GGCT2*, *LSU*, *SULTR1* and *APR*), seven were lower in TaNLP5-OE1 under +S, namely *TaSDI-4A*, *TaGGCT2-6A*, *TaGGCT2-6D*, *TaLSU-1B* (a homeolog of *TaLSU1*) and three *TaSULTR1* homeologs. The other 11, which included the three *TaAPR* homeologs, did not differ. None of the 18 differed under –S (Fig. 4D). We then measured three of these marker genes by RT-qPCR in roots of the two independent lines. The primers for *TaSDI-1* amplify the three homeologs of the *SDI* gene of chromosome group 1, which is different from the group 4 gene to which *TaSDI-4A* belongs. Under +S, *TaSULTR1-4B* and *TaSDI-1* were about fourfold lower in TaNLP5-OE1 and TaNLP5-OE2 than in Fielder, whereas *TaGGCT2-6A* was lower in both lines but significantly so only in TaNLP5-OE2. Sulfate deficiency induced *TaSULTR1-4B* and *TaSDI-1* in the three genotypes but did not change *TaGGCT2-6A* significantly in any of them, and under –S the three genes were significantly lower in both lines than in Fielder (Fig. 4E). The differences in *TaSULTR1-4B* and *TaSDI-1* under +S, and in the three genes under –S, were larger than in the RNA-seq data of TaNLP5-OE1. In that experiment, the *TaSDI-1* homeologs did not differ under +S and none of the marker genes differed under –S (Fig. 4D).

As the module responds to sulfate deficiency, we next asked whether the S status of the overexpressing lines differed from that of Fielder. In both lines, leaf sulfate content was about twice that of Fielder under +S and about half under –S, whereas root sulfate content did not differ significantly (Fig. 4F). Sulfate content per plant showed the same pattern (Supplementary Fig. S6F). Growth and leaf chlorophyll content did not change consistently (Supplementary Fig. S6C–E).

### TaNLP5 binds few genes of the root S-deficiency module *in vitro*

To determine whether TaNLP5 could act directly on the root S-deficiency module genes, we mapped its binding sites in wheat genomic DNA *in vitro* by DAP-seq. The two replicates gave concordant binding profiles and together identified 91 774 peaks (Supplementary Fig. S8). Only 8% of the peaks lay within 10 kb of a gene, less than the 13% expected from GC-matched random regions (Fig. 5A; Supplementary Fig. S9C, D). Almost all the other peaks lay in TEs. CACTA elements contained 45% of the distal peaks, compared with 9% of the distal random regions (Fig. 5A; Supplementary Fig. S9A). TaNLP5 thus bound mostly TE sequences, and a small fraction of its binding sites was close to genes.

**Fig. 5.**
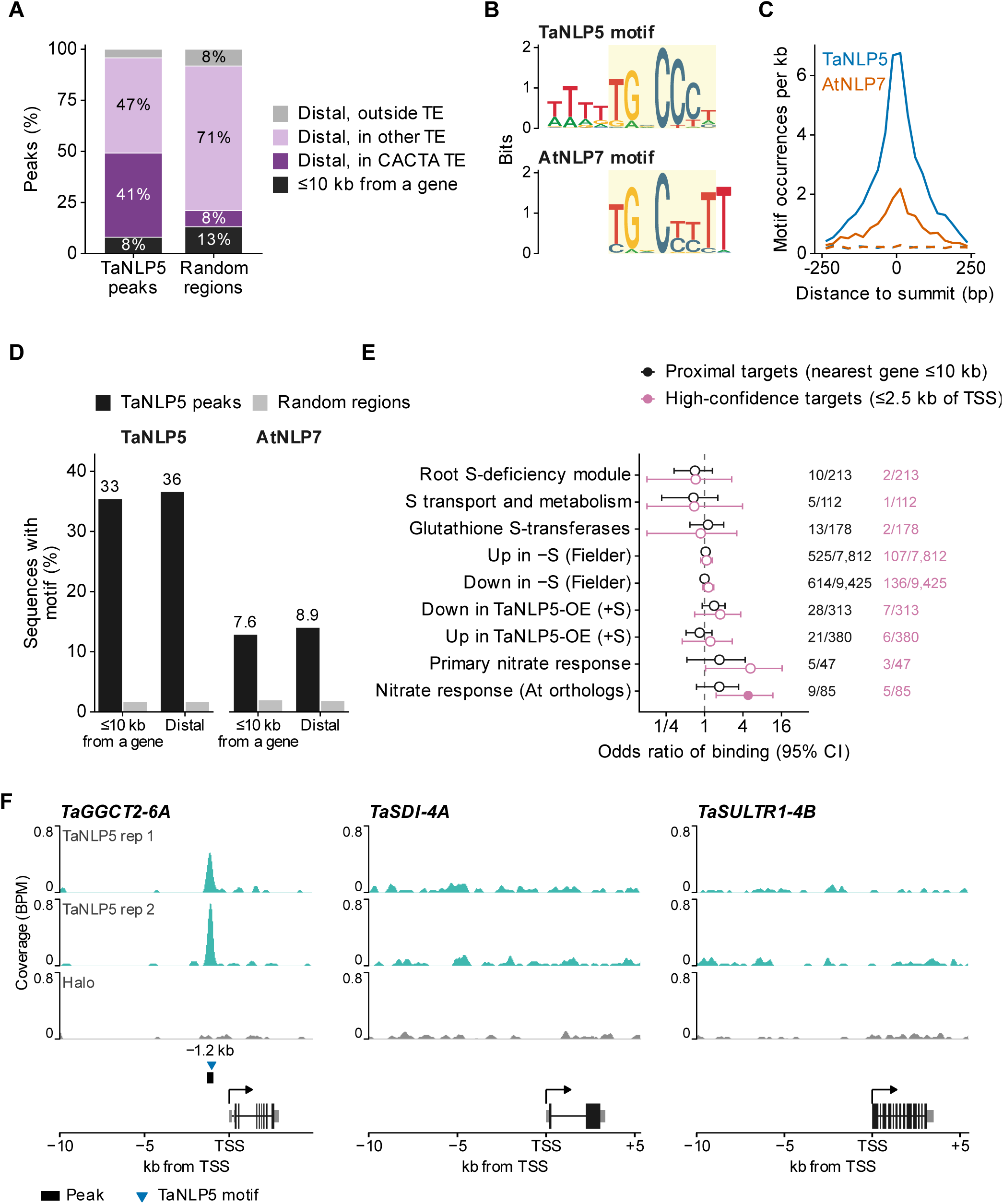
TaNLP5 binds few genes of the root S-deficiency module *in vitro*. (A) Position of the summits of the TaNLP5 DAP-seq peaks (*n*=91 774) and of the centers of as many GC-matched random regions relative to genes and transposable elements (TEs). Distal peaks (>10 kb from the nearest gene) are classified by TE overlap. CACTA, DNA transposons of the CACTA superfamily. (B) Motif discovered *de novo* in peaks outside TEs (TaNLP5 motif), aligned with the JASPAR motif of Arabidopsis NLP7 (AtNLP7 motif; MA1794.2). Shading marks the seven aligned positions. (C) Density of the TaNLP5 (blue) and AtNLP7 (orange) motifs around the summits of the peaks used for motif discovery (solid lines; *n*=3658) and around random regions outside TEs (dashed lines; *n*=14 011). (D) Percentage of peaks within 10 kb of a gene (*n*=7315) or distal (*n*=84 459), and of random regions of each class (*n*=11 986 and 79 788), with each motif within 50 bp of the summit. Values above the bars are odds ratios of peaks relative to random regions (two-sided Fisher’s exact test, *P*<10^−100^ in all comparisons). (E) Enrichment of TaNLP5 proximal targets (nearest gene within 10 kb of a peak; black) and high-confidence targets (peak within 2.5 kb of the transcription start site, TSS; purple) in nine gene sets. Five sets come from the RNA-seq experiments (the root S-deficiency module, genes up- or down-regulated by –S in Fielder roots and genes down- or up-regulated in TaNLP5-OE1 under +S), and the other four are listed in Supplementary Table S3. At orthologs, wheat orthologs of the 50 genes that respond most consistently to nitrate in Arabidopsis roots (Canales *et al*., 2014). Symbols are odds ratios with 95% CIs, and filled symbols indicate FDR<0.05 (two-sided Fisher’s exact test with Benjamini–Hochberg adjustment across the nine gene sets). Numbers on the right give the number of targets and the size of each set. (F) DAP-seq coverage of the two TaNLP5 replicates and of the Halo control, in bins per million mapped reads (BPM), at three genes of the root S-deficiency module, of which only *TaGGCT2-6A* has a peak. Below the tracks are the peak, with its distance to the TSS and the TaNLP5 motif occurrences, and the gene model (thick boxes, coding sequence; thin boxes, untranslated regions; arrow, TSS). Additional loci are shown in Supplementary Fig. S11. **Alt text:** Summary of TaNLP5 DAP-seq data, with the position of the peaks relative to genes and transposable elements, sequence logos of the binding motif, motif enrichment at peak summits, a forest plot of the enrichment of proximal and high-confidence target genes in nine gene sets, and coverage tracks at three sulfur-responsive genes.

We next asked whether this binding was sequence-specific. *De novo* motif discovery in the peaks outside TEs returned a T-rich stretch followed by T-G-N-C-C-C (TaNLP5 motif). This core matches the nitrate-responsive *cis*-element and the DAP-seq motif of rice OsNLP3 (Wang *et al*., 2025), and it shares T-G-N-C with the motif of Arabidopsis NLP7 (AtNLP7 motif), the only NLP motif of the JASPAR 2024 CORE plants collection (Fig. 5B). The TaNLP5 motif was concentrated at the peak summits and occurred as often in the distal peaks (37%) as in the peaks near genes (35%), compared with less than 2% of the random regions (Fig. 5C, D; Supplementary Fig. S9B). The peaks, including those in TEs, reflect sequence-specific binding of TaNLP5 to a motif related to those of other NLPs.

To identify the genes that TaNLP5 could regulate directly, we assigned the peaks to target genes in two ways (Zhang *et al*., 2021; Y. Zhang *et al*., 2022). Proximal targets were the nearest gene to a peak within 10 kb (3557 genes), and high-confidence targets were the genes with a peak within 2.5 kb of their TSS (704 genes). TaNLP5 did not bind the module genes more often than other genes. Ten of the 213 module genes expressed in the hydroponic experiment were proximal targets and two were high-confidence targets, *TaGGCT2-6A* and *TaOPR-2A*. The genes of S transport and metabolism were not enriched among the targets either, and none of the sulfate transporter genes was a target (Fig. 5E; Supplementary Table S3). Of the marker genes that were lower in TaNLP5-OE1 under +S, *TaGGCT2-6A* had a peak 1.2 kb upstream of its TSS, whereas *TaSDI-4A* and *TaSULTR1-4B* had none (Fig. 5F).

We also tested whether the genes bound *in vitro* changed their expression in TaNLP5-OE1. As a set, the high-confidence targets were lower in TaNLP5-OE1 than in Fielder under +S, but they did not differ from all other genes in a competitive test, and the proximal targets did not differ between genotypes (Supplementary Fig. S10A; Supplementary Table S4). Within the module, the genes bound by TaNLP5 responded to its overexpression no differently from the other genes, and only two module genes were among the 49 target genes differentially expressed between genotypes under +S (Supplementary Fig. S10B, C). Binding of TaNLP5 near the module genes therefore does not explain the lower expression of most of them in TaNLP5-OE1.

The low number of bound module genes could result from a low sensitivity of the assay for genes regulated by NLPs. We therefore examined nitrate response genes, which NLPs activate in Arabidopsis and wheat (Konishi and Yanagisawa, 2013; Marchive *et al*., 2013; Xu *et al*., 2025). Unlike the S gene sets, the wheat orthologs of Arabidopsis nitrate-responsive genes were enriched among the high-confidence targets (Fig. 5E). The bound genes included *TaNIR1-6A*, with a peak 10 bp upstream of its TSS that contained both motifs, and two *TaLBD39* homeologs (Supplementary Fig. S11A). None of these genes was higher in TaNLP5-OE1 than in Fielder under +S, and the *TaNIA* homeologs were lower whether or not they were targets (Supplementary Fig. S12). RT-qPCR in the two lines agreed with this result, as *TaNLP5-6D* transcripts were higher in both lines than in Fielder under +S, and *TaNIR1-6A* was six- to eightfold lower (Supplementary Fig. S13). TaNLP5 thus bound wheat nitrate response genes *in vitro*, as expected for an NLP, but did not activate them in TaNLP5-OE1.

As TaNLP5 bound few module genes, we finally asked whether it could act on the module through another TF. Of the 57 TFs differentially expressed between TaNLP5-OE1 and Fielder, two were targets of TaNLP5 (Supplementary Table S5). One of them, *TaHHO5-5B*, had a peak 380 bp downstream of the gene (Supplementary Fig. S11B). It belongs to the HHO family, which includes the *NIGT1* genes that NLPs activate in Arabidopsis (Maeda *et al*., 2018). Its predicted targets in the wheat regulatory network wGRN (Chen *et al*., 2023) were enriched in module genes and in the other genes down-regulated in TaNLP5-OE1 under +S (Supplementary Fig. S14). *TaHHO5-5B* was lower in TaNLP5-OE1 under +S, but so were its two homeologs, which were not targets (Supplementary Fig. S12).

The lower expression of the module in TaNLP5-OE1 raised the question of whether the loss of this NLP has the opposite effect. As no loss-of-function line of *TaNLP5* is available, we examined the published transcriptome of rice seedlings in which *OsNLP6*, the ortholog of *TaNLP5*, was knocked out (Xin *et al*., 2025). Of the 1107 genes differentially expressed between the knockout and the wild type, 12 encode proteins of S transport and metabolism, and 11 of them were more highly expressed in the knockout, compared with 62% of all the differentially expressed genes (Supplementary Table S6). They included the high-affinity sulfate transporter gene *OsSULTR1;1*, whose wheat orthologs include the three *TaSULTR1* homeologs that were lower in TaNLP5-OE1 under +S (Fig. 4D). The wheat orthologs of the other rice genes did not respond consistently to *TaNLP5* overexpression (Supplementary Table S3). Loss of *OsNLP6* in rice and overexpression of *TaNLP5* in wheat thus had opposite effects on the expression of high-affinity sulfate transporter genes.

## Discussion

Sulfur deficiency limits the growth and grain quality of wheat, but the TFs that respond to S availability in its vegetative tissues had not been identified, and it was not known whether NLPs, the TFs of nitrate signaling, are among them. Here, we show that sulfate deficiency induces *TaSLIM1* homeologs in leaves and roots and, mainly in roots, *TaNLP5*, the only *NLP* gene that responded. *TaNLP5* did not behave as an activator of the S-deficiency response. Its overexpression lowered the expression of the root S-deficiency module under sufficient sulfate and changed leaf sulfate content. As TaNLP5 bound few module genes *in vitro*, our results suggest that this NLP restrains the expression of S-responsive genes, that is, the module genes and the S-deficiency marker genes, through an indirect route.

### The transcriptome responded to sulfate deficiency at stem elongation, with *TaSLIM1* homeologs in both tissues

Although sulfate was withheld from sowing, the transcriptional response was almost absent at tillering and appeared at the first stage of stem elongation, together with the first significant decreases in leaf dry weight and root sulfate content (Fig. 1B, C, E). The S reserves of the seed and traces of S in the substrate probably met the demand of the plants until tillering. Sulfate transport responds earlier, within 3–5 d of sulfate withdrawal in wheat and barley roots (Clarkson and Saker, 1989). As the stage and the duration of the treatment changed together in our design, the data show when the response appeared and not whether it depends on development. Under our conditions, transcripts reported S deficiency at stem elongation, one of the stages proposed for tissue tests (Zhao *et al*., 1996; Blake-Kalff *et al*., 2000), but hardly at tillering.

The response was specific to each tissue, but it had a common component. Most genes responded in one tissue only, yet each tissue had a module enriched in GO terms of the response to S starvation, and both modules contained *TaSLIM1* homeologs (Fig. 2B; Supplementary Figs S2, S3). SLIM1 and EIL1 control most of the root response in Arabidopsis, and EIL4 activates low-S-inducible genes in rice roots (Maruyama-Nakashita *et al*., 2006; Dietzen *et al*., 2020; Maruyama *et al*., 2026). The *TaSLIM1* homeologs are thus the candidates for this function in wheat roots and, as two of them were the most connected TFs of the leaf module, possibly in leaves.

### *TaNLP5* is an S deficiency-induced *NLP* gene and the most connected TF of the root S-deficiency module

*TaNLP5-6D* was the most connected TF of the root S-deficiency module and had the largest response to –S, and *TaNLP5* was the only *NLP* gene induced by –S (Figs 2B, 3C). This induction was not limited to one cultivar or growth system, as *TaNLP5-6D* was also induced by –S, to a smaller extent, in hydroponically grown seedlings of cv. Fielder, in which the root S-deficiency module defined in glasshouse-grown Pantera also responded (Fig. 4A, B).

NLPs are known as regulators of nitrate signaling, and the closest relatives of TaNLP5 have this function. TaNLP5 is the ortholog of rice OsNLP6 (Fig. 3B), which is expressed most strongly in roots and promotes nitrate uptake and grain yield (Xin *et al*., 2025), and a paralog of TaNLP7, the wheat NLP characterized in nitrate signaling (Xu *et al*., 2025; Yang *et al*., 2025). The function of NLPs is not limited to nitrate signaling, as NLP7 also represses TFs of the response to water deficit in Arabidopsis (Johnson *et al*., 2026). For S, the earlier evidence was a decrease in the transcripts of several *NLP* genes in Arabidopsis leaves under chronic sulfate limitation (Luo *et al*., 2020), opposite to the induction of *TaNLP5* in wheat roots, in a different species and tissue. *TaNLP5* was induced in roots with lower expression of nitrate assimilation genes (Supplementary Fig. S3), as reported for nitrate reductase in S-deprived tobacco leaves and for nitrate uptake in S-deprived spinach (Migge *et al*., 2000; Prosser *et al*., 2001). An NLP that responds to S deficiency is thus consistent with the coordination of N and S nutrition, and this response made *TaNLP5* the candidate that we tested.

### *TaNLP5* overexpression lowers the expression of the root S-deficiency module under sufficient sulfate and alters leaf sulfate content

A TF that is co-expressed with the S-deficiency response could be one of its activators. The root transcriptome of TaNLP5-OE1 indicates the opposite, as the module score was lower than in Fielder under +S, and so were *TaSDI-4A* and homeologs of *TaGGCT2*, *TaLSU1* and *TaSULTR1* (Fig. 4B, D). The transcriptome of rice plants that lack *OsNLP6* points in the same direction (Xin *et al*., 2025). Genes of S transport and metabolism were more highly expressed in the knockout than in the wild type, among them *OsSULTR1;1*, whose wheat orthologs include the *TaSULTR1* homeologs that were expressed at a lower level in TaNLP5-OE1 (Supplementary Table S6). A higher level of this NLP in wheat and its loss in rice thus had opposite effects on the high-affinity sulfate transporter genes, so the lower expression of these genes in TaNLP5-OE1 is unlikely to be an artifact of constitutive expression. We therefore propose that TaNLP5 and OsNLP6 restrain the expression of S-responsive genes when sulfate is available.

*TaNLP5* is induced by S deficiency. If it also restrains the S-deficiency response, it forms a negative feedback loop, and such a regulator is expected to be co-expressed with the genes of the response, as *TaNLP5* was with the module. TFs of the nitrate response have this function in Arabidopsis. TGA1 and TGA4 bind the promoter of *SULTR1;2* and repress it, and the *tga1 tga4* double mutant has a higher sulfate uptake and a stronger induction of S starvation marker genes under S deficiency (Basu *et al*., 2026). In that study, the short-term effect of nitrate on sulfate uptake was not altered in *nlp6* and *nlp7* mutants, but the effect that we describe involves an *NLP* gene that is itself induced by S deficiency and a sustained change in its level. At the level of the module, the effect of TaNLP5 was limited to sufficient sulfate, as the module reached the same level in TaNLP5-OE1 and in Fielder under –S (Fig. 4B). The three marker genes measured by RT-qPCR, however, were also lower in the two lines under –S (Fig. 4E). We propose that the induction of *TaNLP5* during S deficiency allows the root to lower the response once plant S status recovers.

The overexpressing lines also differed from Fielder in leaf sulfate content, which was higher under +S and lower under –S in two independent lines, whereas root sulfate content and growth were not consistently affected (Fig. 4F; Supplementary Fig. S6C, D). As no sulfate was supplied under –S, the lower content suggests that the lines used the sulfate present in the leaves faster, or allocated less sulfate to them, and not that they took up less. Under +S, the higher content could result from a higher uptake or translocation, or from a slower assimilation. Measurements of sulfate fluxes and S metabolites in the overexpressing lines are needed to identify the process that TaNLP5 affects.

### *In vitro* binding suggests that TaNLP5 acts indirectly on S-responsive genes of wheat roots

Few genes of the root S-deficiency module or of the S transport and metabolism set were targets of TaNLP5 *in vitro*, and neither these sets nor the genes that differed in TaNLP5-OE1 under +S were enriched among the target genes (Fig. 5E). Binding of TaNLP5 near these genes therefore does not account for their lower expression, which suggests that TaNLP5 acts on most of them indirectly. An indirect action agrees with what is known of this group of NLPs. OsNLP6 is a transcriptional activator (Xin *et al*., 2025), as are the NLPs of the nitrate response (Konishi and Yanagisawa, 2013), so the lower expression of S-responsive genes is more likely to follow from the activation of other genes than from repression at their promoters. In Arabidopsis, many of the genes whose response to water deficit depends on NLP7 are likewise not its direct targets (Johnson *et al*., 2026).

The binding data are those expected of an NLP. The motif of TaNLP5 matches the nitrate-responsive *cis*-element (Fig. 5B), the only gene set enriched among its high-confidence targets was that of the wheat orthologs of Arabidopsis nitrate-responsive genes (Fig. 5E), and the bound genes included the nitrite reductase gene *TaNIR1-6A* (Supplementary Fig. S11A). The scarcity of peaks at S-responsive genes is therefore unlikely to result from a lack of sensitivity of the assay. The bound nitrate response genes were not more highly expressed in TaNLP5-OE1 (Supplementary Fig. S12). This is expected if the activity of TaNLP5, like that of NLP7, is controlled at the protein level by nitrate (Marchive *et al*., 2013; Liu *et al*., 2022). The plants received nitrate, so the endogenous NLPs may already have induced these genes, and a higher level of *TaNLP5* transcripts would then not raise their expression further.

DAP-seq shows where TaNLP5 can bind naked genomic DNA, and chromatin and protein partners can change this pattern in the plant, as TabHLH489 inhibits the DNA binding of TaNLP7-3A (Yang *et al*., 2025). Most TaNLP5 binding sites lay in TEs distant from genes (Fig. 5A), as expected from the TE content of the wheat genome and from the location of the binding sites of other TFs (Wicker *et al*., 2018; Zhang *et al*., 2021). CACTA elements are the most abundant DNA transposons of wheat and are more frequent in micrococcal nuclease (MNase)-sensitive than in MNase-resistant chromatin (Wicker *et al*., 2018; Jordan *et al*., 2020), but the TE families reported to carry the binding sites of other TFs are long terminal repeat retrotransposons (Zhang *et al*., 2021; Y. Zhang *et al*., 2022). The proportion of distal peaks in CACTA elements was about five times that of the distal random regions (Fig. 5A), so their abundance does not explain their over-representation among the TaNLP5 sites. The distal sites, 45% of which lay in CACTA elements, contained the TaNLP5 motif as often as the sites near genes (Fig. 5D), which suggests that CACTA elements carry sequences that match the motif. Whether TaNLP5 occupies these sites in roots, and whether they affect the expression of distant genes, remains to be determined.

Two routes could link TaNLP5 to the S-responsive genes, and they are not exclusive. The first is plant S status, as the expression of S-responsive genes decreases when the S status improves. The Arabidopsis homologs of several of the genes with lower expression in TaNLP5-OE1 follow OAS levels (Hirai *et al*., 2003; Hubberten *et al*., 2012). This route agrees with the leaf sulfate content of the overexpressing lines under +S, which was higher than in Fielder when module expression was lower. It does not explain the results under –S, when leaf sulfate content was lower in the lines than in Fielder, but the module score did not differ (Fig. 4B) and the three RT-qPCR marker genes were lower (Fig. 4E). The second route is through TFs regulated by TaNLP5. TaNLP5 bound *TaHHO5-5B in vitro*, *TaHHO5-5B* was lower in TaNLP5-OE1, and its predicted targets were enriched in module genes (Supplementary Fig. S14; Supplementary Table S5). Members of the HHO family promote the expression of *SULTR1;2* in Arabidopsis (Basu *et al*., 2026), so a lower level of *TaHHO5* could contribute to the lower expression of the *TaSULTR1* homeologs. As the two *TaHHO5* homeologs without a peak were also lower, the lower expression of *TaHHO5* may itself follow from the change in S status. Finally, a direct effect is possible for *TaGGCT2-6A*, the only module gene that was a high-confidence target and was lower in TaNLP5-OE1 (Fig. 5F).

## Conclusions

Our results support a working model in which sulfate deficiency induces *TaNLP5* in wheat roots during stem elongation, together with *TaSLIM1* homeologs, and TaNLP5 restrains the expression of S-responsive genes when sulfate is sufficient. TaNLP5 bound few of these genes *in vitro*, which points to plant S status and TFs regulated by TaNLP5 as intermediates. The higher expression of S transport and metabolism genes in rice plants that lack *OsNLP6* suggests that this function is shared by wheat and rice. *TaNLP5* is thus a candidate link between the N and S nutrition of wheat.

## Supplementary data

The following supplementary data are available at *JXB* online.

Fig. S1. Validation by RT-qPCR of the response to sulfate deficiency measured by RNA-seq.

Fig. S2. Tissue specificity of the genes that respond to sulfate deficiency.

Fig. S3. Expression profiles of the co-expression modules of leaves and roots.

Fig. S4. Correlation between the module eigengenes and the sulfate treatment at each developmental stage.

Fig. S5. Phylogenetic tree of the NLP proteins of wheat, rice and Arabidopsis.

Fig. S6. Hydroponic system, growth, chlorophyll content and sulfate content per plant of two independent TaNLP5-OE lines.

Fig. S7. Transgene expression and fold changes of the root S-deficiency module genes.

Fig. S8. Quality control of the TaNLP5 DAP-seq libraries.

Fig. S9. Distribution of the TaNLP5 DAP-seq peaks with respect to transposable elements and genes.

Fig. S10. Response of TaNLP5 target genes to sulfate deficiency and to *TaNLP5* overexpression.

Fig. S11. DAP-seq signal at genes of the primary nitrate response, at *TaHHO5-5B* and at *TaOPR-2A*.

Fig. S12. Expression of primary nitrate response genes in roots of Fielder and TaNLP5-OE1.

Fig. S13. Expression of *TaNLP5-6D* and *TaNIR1-6A* in roots of two independent TaNLP5-OE lines measured by RT-qPCR.

Fig. S14. Predicted targets of *TaHHO5-5B*, a transcription factor that is bound by TaNLP5 and differentially expressed in TaNLP5-OE1.

Table S1. Air temperature, solar radiation and day length during the glasshouse experiment.

Table S2. Primers used for RT-qPCR.

Table S3. Gene sets compared with the TaNLP5 target genes.

Table S4. Gene set tests of the TaNLP5 target genes.

Table S5. Transcription factors differentially expressed in TaNLP5-OE1 and predicted targets of *TaHHO5-5B*.

Table S6. Genes of sulfur transport and metabolism differentially expressed in *OsNLP6* knockout rice seedlings and their wheat orthologs.

Protocol S1. Detailed methods of the RNA-seq, co-expression, phylogenetic, RT-qPCR, DAP-seq and statistical analyses.

## Acknowledgements

The authors acknowledge the academic support and facilities provided by the Universidad Austral de Chile and the Millennium Institute for Integrative Biology (iBio). We thank the Estación Experimental Agropecuaria Austral (EEAA) of the Universidad Austral de Chile for its support.

## Author contributions

JC: conceptualization, formal analysis, funding acquisition, supervision, writing – original draft; AA-M, SV-S, IM, A-PRS and AS: investigation; MAS and SH: resources; CU and EAV: conceptualization, writing – review & editing. All authors read and approved the final manuscript.

## Data availability

The RNA-seq data have been deposited in the NCBI Gene Expression Omnibus (GEO) under accession numbers GSE355439 (leaves and roots of plants grown in the glasshouse) and GSE355438 (roots of Fielder and of line TaNLP5-OE1), and the DAP-seq data under accession number GSE355341. The TaNLP5-OE lines are available from the corresponding author upon request.

## Abbreviations

APR: adenosine 5′-phosphosulfate reductase
CPM: counts per million
CTAB: cetyltrimethylammonium bromide
DAP-seq: DNA affinity purification sequencing
FDR: false discovery rate
GO: Gene Ontology
*hpt*: hygromycin phosphotransferase gene
MNase: micrococcal nuclease
NLP: NIN-LIKE PROTEIN
OAS: *O*-acetylserine
TE: transposable element
TF: transcription factor
TSS: transcription start site

## References

Aarabi F, Kusajima M, Tohge T, et al. 2016. Sulfur deficiency-induced repressor proteins optimize glucosinolate biosynthesis in plants. Science Advances 2, e1601087, 10.1126/sciadv.1601087

Alfatih A, Wu J, Zhang ZS, Xia JQ, Jan SU, Yu LH, Xiang CB. 2020. Rice NIN-LIKE PROTEIN 1 rapidly responds to nitrogen deficiency and improves yield and nitrogen use efficiency. Journal of Experimental Botany 71, 6032–6042, 10.1093/jxb/eraa292

Alvarez JM, Schinke A-L, Brooks MD, et al. 2020. Transient genome-wide interactions of the master transcription factor NLP7 initiate a rapid nitrogen-response cascade. Nature Communications 11, 1157, 10.1038/s41467-020-14979-6

Arenas-M A, Castillo FM, Godoy D, Canales J, Calderini DF. 2022. Transcriptomic and physiological response of durum wheat grain to short-term heat stress during early grain filling. Plants 11, 59, 10.3390/plants11010059

Bartlett A, O’Malley RC, Huang SC, Galli M, Nery JR, Gallavotti A, Ecker JR. 2017. Mapping genome-wide transcription-factor binding sites using DAP-seq. Nature Protocols 12, 1659–1672, 10.1038/nprot.2017.055

Bartlett JG, Alves SC, Smedley M, Snape JW, Harwood WA. 2008. High-throughput *Agrobacterium*-mediated barley transformation. Plant Methods 4, 22, 10.1186/1746-4811-4-22

Basu S, Shukla V, Trivedi I, Yu P, Bechtel H, Koprivova A, Sirko A, Wawrzyńska A, Ristova D. 2026. The primary nitrate response TGA1 and TGA4 transcription factors are negative regulators of sulfate uptake and metabolism. Plant Physiology 201, kiag444, 10.1093/plphys/kiag444

Benjamini Y, Hochberg Y. 1995. Controlling the false discovery rate: a practical and powerful approach to multiple testing. Journal of the Royal Statistical Society: Series B (Methodological) 57, 289–300, 10.1111/j.2517-6161.1995.tb02031.x

Blake-Kalff MMA, Hawkesford MJ, Zhao FJ, McGrath SP. 2000. Diagnosing sulfur deficiency in field-grown oilseed rape (*Brassica napus* L.) and wheat (*Triticum aestivum* L.). Plant and Soil 225, 95–107, 10.1023/A:1026503812267

Borrill P, Ramirez-Gonzalez R, Uauy C. 2016. expVIP: a customizable RNA-seq data analysis and visualization platform. Plant Physiology 170, 2172–2186, 10.1104/pp.15.01667

Bray NL, Pimentel H, Melsted P, Pachter L. 2016. Near-optimal probabilistic RNA-seq quantification. Nature Biotechnology 34, 525–527, 10.1038/nbt.3519

Buchner P, Parmar S, Kriegel A, Carpentier M, Hawkesford MJ. 2010. The sulfate transporter family in wheat: tissue-specific gene expression in relation to nutrition. Molecular Plant 3, 374–389, 10.1093/mp/ssp119

Canales J, Moyano TC, Villarroel E, Gutiérrez RA. 2014. Systems analysis of transcriptome data provides new hypotheses about *Arabidopsis* root response to nitrate treatments. Frontiers in Plant Science 5, 22, 10.3389/fpls.2014.00022

Capella-Gutiérrez S, Silla-Martínez JM, Gabaldón T. 2009. trimAl: a tool for automated alignment trimming in large-scale phylogenetic analyses. Bioinformatics 25, 1972–1973, 10.1093/bioinformatics/btp348

Chen S. 2023. Ultrafast one-pass FASTQ data preprocessing, quality control, and deduplication using fastp. iMeta 2, e107, 10.1002/imt2.107

Chen Y, Guo Y, Guan P, et al. 2023. A wheat integrative regulatory network from large-scale complementary functional datasets enables trait-associated gene discovery for crop improvement. Molecular Plant 16, 393–414, 10.1016/j.molp.2022.12.019

Clarkson DT, Saker LR. 1989. Sulphate influx in wheat and barley roots becomes more sensitive to specific protein-binding reagents when plants are sulphate-deficient. Planta 178, 249–257, 10.1007/BF00393201

Curtis TY, Raffan S, Wan Y, King R, Gonzalez-Uriarte A, Halford NG. 2019. Contrasting gene expression patterns in grain of high and low asparagine wheat genotypes in response to sulphur supply. BMC Genomics 20, 628, 10.1186/s12864-019-5991-8

Dai Z, Plessis A, Vincent J, et al. 2015. Transcriptional and metabolic alternations rebalance wheat grain storage protein accumulation under variable nitrogen and sulfur supply. The Plant Journal 83, 326–343, 10.1111/tpj.12881

Danecek P, Bonfield JK, Liddle J, et al. 2021. Twelve years of SAMtools and BCFtools. GigaScience 10, giab008, 10.1093/gigascience/giab008

Dietzen C, Koprivova A, Whitcomb SJ, Langen G, Jobe TO, Hoefgen R, Kopriva S. 2020. The transcription factor EIL1 participates in the regulation of sulfur-deficiency response. Plant Physiology 184, 2120–2136, 10.1104/pp.20.01192

Dunnett CW. 1955. A multiple comparison procedure for comparing several treatments with a control. Journal of the American Statistical Association 50, 1096–1121, 10.1080/01621459.1955.10501294

Feinberg A, Stenke A, Peter T, Hinckley E-LS, Driscoll CT, Winkel LHE. 2021. Reductions in the deposition of sulfur and selenium to agricultural soils pose risk of future nutrient deficiencies. Communications Earth & Environment 2, 101, 10.1038/s43247-021-00172-0

Fernández JD, Miño I, Canales J, Vidal EA. 2024. Gene regulatory networks underlying sulfate deficiency responses in plants. Journal of Experimental Botany 75, 2781–2798, 10.1093/jxb/erae051

Fu L, Niu B, Zhu Z, Wu S, Li W. 2012. CD-HIT: accelerated for clustering the next-generation sequencing data. Bioinformatics 28, 3150–3152, 10.1093/bioinformatics/bts565

Godfrey D, Hawkesford MJ, Powers SJ, Millar S, Shewry PR. 2010. Effects of crop nutrition on wheat grain composition and end use quality. Journal of Agricultural and Food Chemistry 58, 3012–3021, 10.1021/jf9040645

Grant CE, Bailey TL, Noble WS. 2011. FIMO: scanning for occurrences of a given motif. Bioinformatics 27, 1017–1018, 10.1093/bioinformatics/btr064

Gupta S, Stamatoyannopoulos JA, Bailey TL, Noble WS. 2007. Quantifying similarity between motifs. Genome Biology 8, R24, 10.1186/gb-2007-8-2-r24

Gupta S, Yadav BS, Raj U, Freilich S, Varadwaj PK. 2017. Transcriptomic analysis of soil grown *T. aestivum* cv. root to reveal the changes in expression of genes in response to multiple nutrients deficiency. Frontiers in Plant Science 8, 1025, 10.3389/fpls.2017.01025

Haque AFMM, Takahashi H, Rouached H. 2026. Sulfur in dialogue with phosphorus, nitrogen, and iron: regulatory networks in plant nutrient homeostasis. Journal of Experimental Botany 77, 6048–6061, 10.1093/jxb/erag119

Hayta S, Smedley MA, Demir SU, Blundell R, Hinchliffe A, Atkinson N, Harwood WA. 2019. An efficient and reproducible *Agrobacterium*-mediated transformation method for hexaploid wheat (*Triticum aestivum* L.). Plant Methods 15, 121, 10.1186/s13007-019-0503-z

Hayta S, Smedley MA, Clarke M, Forner M, Harwood WA. 2021. An efficient *Agrobacterium*-mediated transformation protocol for hexaploid and tetraploid wheat. Current Protocols 1, e58, 10.1002/cpz1.58

Hayta S, Smedley MA, Bayraktar M, Forner M, Backhaus A, Lister C, Clarke M, Uauy C, Griffiths S. 2026. Controlling GRF4-GIF1 expression for efficient, genotype-independent transformation across wheat cultivars. The Plant Journal 125, e70799, 10.1111/tpj.70799

Hesse H, Nikiforova V, Gakière B, Hoefgen R. 2004. Molecular analysis and control of cysteine biosynthesis: integration of nitrogen and sulphur metabolism. Journal of Experimental Botany 55, 1283–1292, 10.1093/jxb/erh136

Hirai MY, Fujiwara T, Awazuhara M, Kimura T, Noji M, Saito K. 2003. Global expression profiling of sulfur-starved *Arabidopsis* by DNA macroarray reveals the role of *O*-acetyl-L-serine as a general regulator of gene expression in response to sulfur nutrition. The Plant Journal 33, 651–663, 10.1046/j.1365-313x.2003.01658.x

Hoang DT, Chernomor O, von Haeseler A, Minh BQ, Vinh LS. 2018. UFBoot2: improving the ultrafast bootstrap approximation. Molecular Biology and Evolution 35, 518–522, 10.1093/molbev/msx281

Howarth JR, Parmar S, Jones J, et al. 2008. Co-ordinated expression of amino acid metabolism in response to N and S deficiency during wheat grain filling. Journal of Experimental Botany 59, 3675–3689, 10.1093/jxb/ern218

Howarth JR, Parmar S, Barraclough PB, Hawkesford MJ. 2009. A sulphur deficiency-induced gene, *sdi1*, involved in the utilization of stored sulphate pools under sulphur-limiting conditions has potential as a diagnostic indicator of sulphur nutritional status. Plant Biotechnology Journal 7, 200–209, 10.1111/j.1467-7652.2008.00391.x

Hubberten H-M, Klie S, Caldana C, Degenkolbe T, Willmitzer L, Hoefgen R. 2012. Additional role of *O*-acetylserine as a sulfur status-independent regulator during plant growth. The Plant Journal 70, 666–677, 10.1111/j.1365-313X.2012.04905.x

IWGSC (International Wheat Genome Sequencing Consortium). 2018. Shifting the limits in wheat research and breeding using a fully annotated reference genome. Science 361, eaar7191, 10.1126/science.aar7191

Johnson NR, Moyano TC, Araus V, et al. 2026. Antagonistic regulation of nitrogen and drought signaling mediated by NIN-like protein 7 transcription factor in *Arabidopsis thaliana*. Proceedings of the National Academy of Sciences, USA 123, e2509904122, 10.1073/pnas.2509904122

Jordan KW, He F, de Soto MF, Akhunova A, Akhunov E. 2020. Differential chromatin accessibility landscape reveals structural and functional features of the allopolyploid wheat chromosomes. Genome Biology 21, 176, 10.1186/s13059-020-02093-1

Joshi NC, Meyer AJ, Bangash SAK, Zheng Z-L, Leustek T. 2019. *Arabidopsis* γ-glutamylcyclotransferase affects glutathione content and root system architecture during sulfur starvation. New Phytologist 221, 1387–1397, 10.1111/nph.15466

Kalyaanamoorthy S, Minh BQ, Wong TKF, von Haeseler A, Jermiin LS. 2017. ModelFinder: fast model selection for accurate phylogenetic estimates. Nature Methods 14, 587–589, 10.1038/nmeth.4285

Katoh K, Standley DM. 2013. MAFFT multiple sequence alignment software version 7: improvements in performance and usability. Molecular Biology and Evolution 30, 772–780, 10.1093/molbev/mst010

Konishi M, Yanagisawa S. 2013. *Arabidopsis* NIN-like transcription factors have a central role in nitrate signalling. Nature Communications 4, 1617, 10.1038/ncomms2621

Kopriva S, Rennenberg H. 2004. Control of sulphate assimilation and glutathione synthesis: interaction with N and C metabolism. Journal of Experimental Botany 55, 1831–1842, 10.1093/jxb/erh203

Koprivova A, Suter M, Op den Camp R, Brunold C, Kopriva S. 2000. Regulation of sulfate assimilation by nitrogen in *Arabidopsis*. Plant Physiology 122, 737–746, 10.1104/pp.122.3.737

Kumar A, Batra R, Gahlaut V, et al. 2018. Genome-wide identification and characterization of gene family for RWP-RK transcription factors in wheat (*Triticum aestivum* L.). PLoS ONE 13, e0208409, 10.1371/journal.pone.0208409

Lamig L, Moreno S, Álvarez JM, Gutiérrez RA. 2022. Molecular mechanisms underlying nitrate responses in plants. Current Biology 32, R433–R439, 10.1016/j.cub.2022.03.022

Langfelder P, Horvath S. 2008. WGCNA: an R package for weighted correlation network analysis. BMC Bioinformatics 9, 559, 10.1186/1471-2105-9-559

Leustek T, Martin MN, Bick J-A, Davies JP. 2000. Pathways and regulation of sulfur metabolism revealed through molecular and genetic studies. Annual Review of Plant Physiology and Plant Molecular Biology 51, 141–165, 10.1146/annurev.arplant.51.1.141

Li H. 2013. Aligning sequence reads, clone sequences and assembly contigs with BWA-MEM. arXiv, preprint, 10.48550/arXiv.1303.3997

Lichtenthaler HK, Wellburn AR. 1983. Determinations of total carotenoids and chlorophylls *a* and *b* of leaf extracts in different solvents. Biochemical Society Transactions 11, 591–592, 10.1042/bst0110591

Liu KH, Liu M, Lin Z, et al. 2022. NIN-like protein 7 transcription factor is a plant nitrate sensor. Science 377, 1419–1425, 10.1126/science.add1104

Love MI, Huber W, Anders S. 2014. Moderated estimation of fold change and dispersion for RNA-seq data with DESeq2. Genome Biology 15, 550, 10.1186/s13059-014-0550-8

Lun ATL, Chen Y, Smyth GK. 2016. It’s DE-licious: a recipe for differential expression analyses of RNA-seq experiments using quasi-likelihood methods in edgeR. Methods in Molecular Biology 1418, 391–416, 10.1007/978-1-4939-3578-9_19

Luo J, Havé M, Clément G, Tellier F, Balliau T, Launay-Avon A, Guérard F, Zivy M, Masclaux-Daubresse C. 2020. Integrating multiple omics to identify common and specific molecular changes occurring in *Arabidopsis* under chronic nitrate and sulfate limitations. Journal of Experimental Botany 71, 6471–6490, 10.1093/jxb/eraa337

Machanick P, Bailey TL. 2011. MEME-ChIP: motif analysis of large DNA datasets. Bioinformatics 27, 1696–1697, 10.1093/bioinformatics/btr189

Maeda Y, Konishi M, Kiba T, Sakuraba Y, Sawaki N, Kurai T, Ueda Y, Sakakibara H, Yanagisawa S. 2018. A NIGT1-centred transcriptional cascade regulates nitrate signalling and incorporates phosphorus starvation signals in *Arabidopsis*. Nature Communications 9, 1376, 10.1038/s41467-018-03832-6

Marchive C, Roudier F, Castaings L, Bréhaut V, Blondet E, Colot V, Meyer C, Krapp A. 2013. Nuclear retention of the transcription factor NLP7 orchestrates the early response to nitrate in plants. Nature Communications 4, 1713, 10.1038/ncomms2650

Maruyama K, Tsujimoto Y, Kishimoto M, Yoshiwara K, Sakai H, Sakurai T, Sakamoto S, Mitsuda N, Maruyama-Nakashita A. 2026. Identification and characterization of low-sulfur-inducible genes and pathways in roots of upland and lowland rice grown under hydroponic and soil conditions. Journal of Experimental Botany 77, 6193–6208, 10.1093/jxb/erag001

Maruyama-Nakashita A, Nakamura Y, Tohge T, Saito K, Takahashi H. 2006. *Arabidopsis* SLIM1 is a central transcriptional regulator of plant sulfur response and metabolism. The Plant Cell 18, 3235–3251, 10.1105/tpc.106.046458

McCarthy DJ, Smyth GK. 2009. Testing significance relative to a fold-change threshold is a TREAT. Bioinformatics 25, 765–771, 10.1093/bioinformatics/btp053

Migge A, Bork C, Hell R, Becker TW. 2000. Negative regulation of nitrate reductase gene expression by glutamine or asparagine accumulating in leaves of sulfur-deprived tobacco. Planta 211, 587–595, 10.1007/s004250000322

Minh BQ, Schmidt HA, Chernomor O, Schrempf D, Woodhams MD, von Haeseler A, Lanfear R. 2020. IQ-TREE 2: new models and efficient methods for phylogenetic inference in the genomic era. Molecular Biology and Evolution 37, 1530–1534, 10.1093/molbev/msaa015

Moss HJ, Wrigley CW, MacRitchie F, Randall PJ. 1981. Sulfur and nitrogen fertilizer effects on wheat. II. Influence on grain quality. Australian Journal of Agricultural Research 32, 213–226, 10.1071/AR9810213

Muttucumaru N, Halford NG, Elmore JS, Dodson AT, Parry M, Shewry PR, Mottram DS. 2006. Formation of high levels of acrylamide during the processing of flour derived from sulfate-deprived wheat. Journal of Agricultural and Food Chemistry 54, 8951–8955, 10.1021/jf0623081

O’Malley RC, Huang SC, Song L, Lewsey MG, Bartlett A, Nery JR, Galli M, Gallavotti A, Ecker JR. 2016. Cistrome and epicistrome features shape the regulatory DNA landscape. Cell 165, 1280–1292, 10.1016/j.cell.2016.04.038

Piotrowska J, Wawrzyńska A, Olszak M, Krzyszton M, Apodiakou A, Alseekh S, Ramos JML, Hoefgen R, Kopriva S, Sirko A. 2024. Analysis of the quadruple *lsu* mutant reveals molecular determinants of the role of LSU proteins in sulfur assimilation in *Arabidopsis*. The Plant Journal 120, 2919–2936, 10.1111/tpj.17155

Prosser IM, Purves JV, Saker LR, Clarkson DT. 2001. Rapid disruption of nitrogen metabolism and nitrate transport in spinach plants deprived of sulphate. Journal of Experimental Botany 52, 113–121, 10.1093/jexbot/52.354.113

Quinlan AR, Hall IM. 2010. BEDTools: a flexible suite of utilities for comparing genomic features. Bioinformatics 26, 841–842, 10.1093/bioinformatics/btq033

Ramírez F, Ryan DP, Grüning B, Bhardwaj V, Kilpert F, Richter AS, Heyne S, Dündar F, Manke T. 2016. deepTools2: a next generation web server for deep-sequencing data analysis. Nucleic Acids Research 44, W160–W165, 10.1093/nar/gkw257

Rauluseviciute I, Riudavets-Puig R, Blanc-Mathieu R, et al. 2024. JASPAR 2024: 20th anniversary of the open-access database of transcription factor binding profiles. Nucleic Acids Research 52, D174–D182, 10.1093/nar/gkad1059

Ritchie ME, Phipson B, Wu D, Hu Y, Law CW, Shi W, Smyth GK. 2015. limma powers differential expression analyses for RNA-sequencing and microarray studies. Nucleic Acids Research 43, e47, 10.1093/nar/gkv007

Robinson MD, Oshlack A. 2010. A scaling normalization method for differential expression analysis of RNA-seq data. Genome Biology 11, R25, 10.1186/gb-2010-11-3-r25

Robinson MD, McCarthy DJ, Smyth GK. 2010. edgeR: a Bioconductor package for differential expression analysis of digital gene expression data. Bioinformatics 26, 139–140, 10.1093/bioinformatics/btp616

Salvagiotti F, Castellarín JM, Miralles DJ, Pedrol HM. 2009. Sulfur fertilization improves nitrogen use efficiency in wheat by increasing nitrogen uptake. Field Crops Research 113, 170–177, 10.1016/j.fcr.2009.05.003

Shen W, Le S, Li Y, Hu F. 2016. SeqKit: a cross-platform and ultrafast toolkit for FASTA/Q file manipulation. PLoS ONE 11, e0163962, 10.1371/journal.pone.0163962

Shiferaw B, Smale M, Braun H-J, Duveiller E, Reynolds M, Muricho G. 2013. Crops that feed the world 10. Past successes and future challenges to the role played by wheat in global food security. Food Security 5, 291–317, 10.1007/s12571-013-0263-y

Shinmachi F, Buchner P, Stroud JL, Parmar S, Zhao FJ, McGrath SP, Hawkesford MJ. 2010. Influence of sulfur deficiency on the expression of specific sulfate transporters and the distribution of sulfur, selenium, and molybdenum in wheat. Plant Physiology 153, 327–336, 10.1104/pp.110.153759

Sigalas PP, Buchner P, Kröper A, Hawkesford MJ. 2024. The functional diversity of the high-affinity nitrate transporter gene family in hexaploid wheat: insights from distinct expression profiles. International Journal of Molecular Sciences 25, 509, 10.3390/ijms25010509

Smedley MA, Hayta S, Clarke M, Harwood WA. 2021. CRISPR-Cas9 based genome editing in wheat. Current Protocols 1, e65, 10.1002/cpz1.65

Song Y, Wan GY, Wang JX, et al. 2023. Balanced nitrogen-iron sufficiency boosts grain yield and nitrogen use efficiency by promoting tillering. Molecular Plant 16, 1661–1677, 10.1016/j.molp.2023.09.004

Takahashi H, Kopriva S, Giordano M, Saito K, Hell R. 2011. Sulfur assimilation in photosynthetic organisms: molecular functions and regulations of transporters and assimilatory enzymes. Annual Review of Plant Biology 62, 157–184, 10.1146/annurev-arplant-042110-103921

Ueda Y, Kiba T, Yanagisawa S. 2020. Nitrate-inducible NIGT1 proteins modulate phosphate uptake and starvation signalling via transcriptional regulation of *SPX* genes. The Plant Journal 102, 448–466, 10.1111/tpj.14637

Uribe F, Henríquez-Valencia C, Arenas-M A, Medina J, Vidal EA, Canales J. 2022. Evolutionary and gene expression analyses reveal new insights into the role of *LSU* gene-family in plant responses to sulfate-deficiency. Plants 11, 1526, 10.3390/plants11121526

Wang S, Ye H, Yang C, et al. 2025. OsNLP3 and OsPHR2 orchestrate direct and mycorrhizal pathways for nitrate uptake by regulating NAR2.1–NRT2s complexes in rice. Proceedings of the National Academy of Sciences, USA 122, e2416345122, 10.1073/pnas.2416345122

Wicker T, Gundlach H, Spannagl M, et al. 2018. Impact of transposable elements on genome structure and evolution in bread wheat. Genome Biology 19, 103, 10.1186/s13059-018-1479-0

Wrigley CW, du Cros DL, Archer MJ, Downie PG, Roxburgh CM. 1980. The sulfur content of wheat endosperm proteins and its relevance to grain quality. Australian Journal of Plant Physiology 7, 755–766, 10.1071/PP9800755

Wu D, Smyth GK. 2012. Camera: a competitive gene set test accounting for inter-gene correlation. Nucleic Acids Research 40, e133, 10.1093/nar/gks461

Wu D, Lim E, Vaillant F, Asselin-Labat ML, Visvader JE, Smyth GK. 2010. ROAST: rotation gene set tests for complex microarray experiments. Bioinformatics 26, 2176–2182, 10.1093/bioinformatics/btq401

Wu T, Hu E, Xu S, et al. 2021. clusterProfiler 4.0: a universal enrichment tool for interpreting omics data. The Innovation 2, 100141, 10.1016/j.xinn.2021.100141

Xin W, Zheng H, Yang L, et al. 2025. Genome-wide association studies identify *OsNLP6* as a key regulator of nitrogen use efficiency in rice. Plant Biotechnology Journal 23, 5110–5125, 10.1111/pbi.70296

Xu W, Chen Y, Niu Y, et al. 2025. An incoherent feed-forward loop coordinates nitrate uptake and tillering in wheat. Molecular Plant 18, 1881–1900, 10.1016/j.molp.2025.09.020

Yang F, Li X, Liu S, Lyu J, Ge Z, Bai MY. 2025. TabHLH489 suppresses nitrate signaling by inhibiting the function of TaNLP7-3A in wheat. Journal of Integrative Plant Biology 67, 1162–1178, 10.1111/jipb.13832

Yu G, Hatta A, Periyannan S, Lagudah E, Wulff BBH. 2017. Isolation of wheat genomic DNA for gene mapping and cloning. Methods in Molecular Biology 1659, 207–213, 10.1007/978-1-4939-7249-4_18

Yu Z, Juhasz A, Islam S, Diepeveen D, Zhang J, Wang P, Ma W. 2018. Impact of mid-season sulphur deficiency on wheat nitrogen metabolism and biosynthesis of grain protein. Scientific Reports 8, 2499, 10.1038/s41598-018-20935-8

Zadoks JC, Chang TT, Konzak CF. 1974. A decimal code for the growth stages of cereals. Weed Research 14, 415–421, 10.1111/j.1365-3180.1974.tb01084.x

Zamboni A, Celletti S, Zenoni S, Astolfi S, Varanini Z. 2017. Root physiological and transcriptional response to single and combined S and Fe deficiency in durum wheat. Environmental and Experimental Botany 143, 172–184, 10.1016/j.envexpbot.2017.09.002

Zenzen I, Cassol D, Westhoff P, Kopriva S, Ristova D. 2024. Transcriptional and metabolic profiling of sulfur starvation response in two monocots. BMC Plant Biology 24, 257, 10.1186/s12870-024-04948-2

Zhang Q, Wang J, Deng F, et al. 2015. TqPCR: a touchdown qPCR assay with significantly improved detection sensitivity and amplification efficiency of SYBR Green qPCR. PLoS ONE 10, e0132666, 10.1371/journal.pone.0132666

Zhang Y, Liu T, Meyer CA, et al. 2008. Model-based analysis of ChIP-Seq (MACS). Genome Biology 9, R137, 10.1186/gb-2008-9-9-r137

Zhang Y, Li Z, Zhang Y, et al. 2021. Evolutionary rewiring of the wheat transcriptional regulatory network by lineage-specific transposable elements. Genome Research 31, 2276–2289, 10.1101/gr.275658.121

Zhang Y, Li Z, Liu J, et al. 2022. Transposable elements orchestrate subgenome-convergent and -divergent transcription in common wheat. Nature Communications 13, 6940, 10.1038/s41467-022-34290-w

Zhang ZS, Xia JQ, Alfatih A, et al. 2022. Rice NIN-LIKE PROTEIN 3 modulates nitrogen use efficiency and grain yield under nitrate-sufficient conditions. Plant, Cell & Environment 45, 1520–1536, 10.1111/pce.14294

Zhao FJ, Hawkesford MJ, Warrilow AGS, McGrath SP, Clarkson DT. 1996. Responses of two wheat varieties to sulphur addition and diagnosis of sulphur deficiency. Plant and Soil 181, 317–327, 10.1007/BF00012066

Zhao FJ, Hawkesford MJ, McGrath SP. 1999. Sulphur assimilation and effects on yield and quality of wheat. Journal of Cereal Science 30, 1–17, 10.1006/jcrs.1998.0241

Zhao S, Fernald RD. 2005. Comprehensive algorithm for quantitative real-time polymerase chain reaction. Journal of Computational Biology 12, 1047–1064, 10.1089/cmb.2005.12.1047

Zhu T, Wang L, Rimbert H, et al. 2021. Optical maps refine the bread wheat *Triticum aestivum* cv. Chinese Spring genome assembly. The Plant Journal 107, 303–314, 10.1111/tpj.15289

